# Intercellular adhesion triggers a mechanical transition in the actin cortex

**DOI:** 10.64898/2026.12.01.770615

**Authors:** Hugo Lachuer, Joseph Vermeil, Anumita Jawahar, Philippe P. Girard, Cara J. Gottardi, Sophie Brasselet, Manos Mavrakis, Olivia du Roure, Julien Heuvingh, Nicolas Borghi

## Abstract

Intercellular adhesion is a key feature of multicellular organisms, necessary to build complex tissues. In animal cells, intercellular adhesion relies on specialized adhesion proteins physically connected to a layer of actin filaments underlying the plasma membrane, the actin cortex. How the actin cortex mechanically adapts at intercellular contacts is still poorly understood, as are the molecular and structural determinants of this adaptation. To address this question, we combined mechanical characterization of the cortex with a magnetic pincher, together with architectural characterization using quantitative high-resolution and polarization-resolved fluorescence microscopy on epithelial cells whose intercellular contacts were pharmacologically or genetically challenged. Our results reveal that intercellular adhesion makes the cortex approximately twice thinner and three times stiffer compared to contact-free cell surfaces. This mechanical adaptation arises at the first intercellular adhesion in a cell doublet and is independent of epithelial cell density within the tissue. Furthermore, it is calcium-dependent and requires α-catenin, the linker of the cortex to cadherin complexes, but does not rely on a specific cadherin type. Remarkably, the thinning of the cortex does not rely on a change in cortical actin turn-over. Rather, the cortex densifies at constant actin quantity, thereby promoting its stiffening. This densification emerges from the remodelling of the actin network whereby actin filaments become more disordered and less aligned with the cell cortex. Taken together, our results show how the actin cortex mechanically adapts to multicellularity and reveal the molecular and structural underpinnings of this mesoscopic mechanical transition.

## Introduction

Multicellularity is a key evolutionary novelty that appeared independently at least 20 times in eukaryotes^1,2^. It led to the emergence and the diversification of new taxa, and the formation of specialized tissues such as epithelia. In metazoans, the phenotypic plasticity of epithelial cells allows them to recover features associated with a unicellular lifestyle. This capacity is leveraged in a variety of physiological situations during development, regeneration and healing through the processes of epithelial-mesenchymal transitions (EMTs), whereby epithelial cells lose their intercellular contacts and acquire a more migratory phenotype^3^. In cancer cells, EMT enables cell dissemination and metastasis, features perceived as reminiscent of an ancestral unicellular lifestyle^3,4^.

Epithelial intercellular adhesion relies on specialized adhesion complexes, among which adherens junctions (AJs) are mechanically connected to the actin cortex^5,6^. The actin cortex is a thin layer of actin filaments (F-actin), crosslinkers, regulators and myosin motors, that lies beneath the plasma membrane^7^. The cortex is essential to key unicellular properties: it confers shape, mechanical resistance, drives cytokinesis, and regulates cell migration^7,8^. Additionally, the evolution of multicellularity gave it new roles, from the regulation of intercellular adhesion to tissue morphogenesis^9,10^. Mechanically, intercellular adhesion requires differential interfacial tension between intercellular contacts and free cell surfaces, to which the actin cortex provides an essential contribution downstream of Cell Adhesion Molecules (CAM)^9,10^. In AJs, the cadherin-catenin complex remodels the underlying cortex, notably through RhoGTPase signaling^11^. Thereby, the homophilic interactions of cadherins lead to the recruitment of the Arp2/3 complex^12–17^ that builds branched actin networks, and of formin that polymerizes linear F-actin^18^. At the ultrastructural level, Platinum Replica Electron Microscopy gives a picture of the cortex at endothelial AJs in which a layer of Arp2/3-branched actin is sandwiched between cadherins at the plasma membrane and a layer of linear F-actin with non muscular myosin II (NMII) on the cytosolic side^19^. Polarization-resolved microscopy also provides a quantitative characterization of the molecular orientational order of actin filaments at intercellular contacts during the particular case of *Drosophila* embryo cellularization^20^. Yet, the mechanical consequences of such biochemical and architectural remodelling remain poorly understood.

Previous attempts to explain how the mechanical properties of the cortex emerge from its molecular and structural features focused on *in vitro* systems and isolated cells. The mesh size of an *in vitro* actin gel correlates with its stiffness, as predicted by semiflexible polymer theory^21^. At the molecular level, it depends on the crosslinker-to-actin ratio^21^. The same relationship between mesh size and stiffness was measured in the actin cortex of isolated cells^22^. Cortex stiffness also depends on actin density, as revealed recently using a magnetic pincher approach, and it tied to cortex thickness by the conservation of cortical actin quantity^23^. Cortex thickness is itself regulated by various proteins, notably by actin filament length regulators, including formin^24^. Interestingly, formin activity depends on the distance between the cortex and the plasma membrane^25^. These results illustrate the entanglement between the biochemical composition, the architecture and the mechanics of the cortex.

In contrast, our understanding of cortical mechanics in tissues is still limited due to the instrumental difficulty of probing directly intercellular contacts within tissues. Previous attempts have either been limited to non-contacting cell surfaces and/or have used different instrumental strategies preventing any comparison with isolated cells^26–29^. As a consequence, how the remodelling of the cortex by intercellular adhesion sets its mechanical properties is still poorly understood.

To address this, we adapted the magnetic cell pincher to epithelia and combined this mechanical characterization of the cortex with high-resolution and polarized fluorescence microscopies in live cells within epithelia, in isolation, and upon genetic and pharmacological perturbations of essential factors of intercellular adhesion and actin organization. Our results show that intercellular adhesion mediated by AJs triggers a mechanical transition in the actin cortex, characterized by its thinning, densification, and stiffening at constant cortical actin quantity and turnover, in a manner quantitatively predicted by the molecular alignment and orientational order of actin filaments.

## Results

### Intercellular adhesion makes cortex stiffer and thinner

To quantify how intercellular adhesion changes cortex mechanics we used the magnetic pincher^30,31^. The approach relies on a pair of super-paramagnetic beads that attract each other with a controllable force, compressing the material between them (**Fig. S1A**). We probed the cortex mechanics of free cell surfaces with an internalized bead and an extracellular bead, as previously done^23,30^. Additionally, we probed the cortex mechanics in the lateral region of intercellular contacts, at mid-distance from the basal and apical surfaces, within an epithelium with a pair of beads internalized in two neighboring cells (**Fig. 1A**). We applied cycles of compression-decompression to the actin cortex by controlling the external magnetic field (**Fig. S1B**). The force before compression was near zero and reached ~1nN, while the decompression was only partial, with an intermediate level of force maintained between cycles to keep beads close to each other (**Fig. S1C**). This resulted in compression-relaxation curves that showed a hysteresis (**Fig. 1B**) as already observed in other cell types^23,30^ and in *in vitro* reconstituted actin networks^32^. We fitted the compression curve with the Chadwick model, an adaptation of the Hertzian contact in which the contact area is of the same order of magnitude as the thickness of the probed material^33^. The fit gives the unloaded thickness of a single cortex *h*_0,p_ as well as its elastic modulus *E*.

**Fig. 1.**
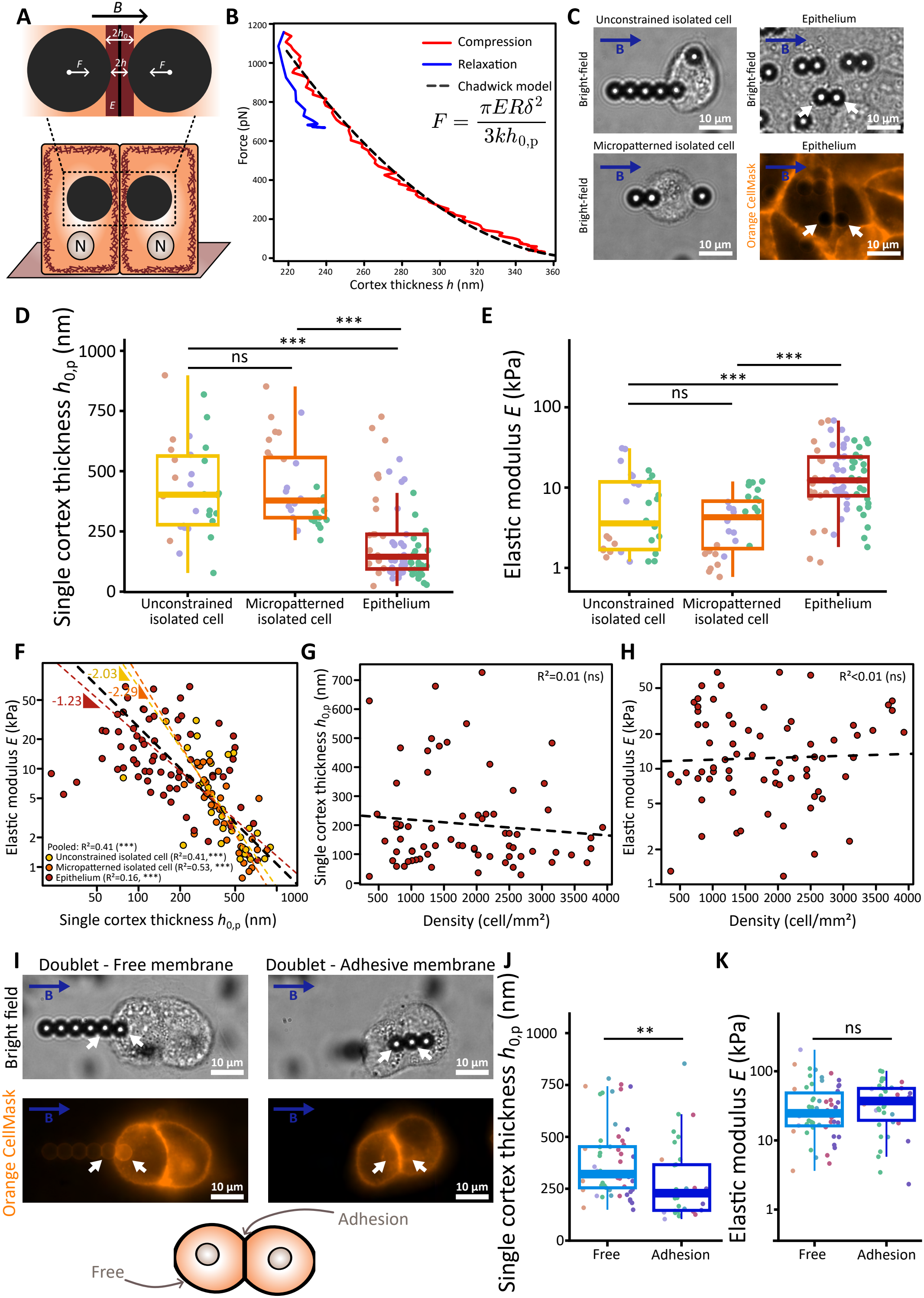
Intercellular adhesion triggers a mechanical transition in the actin cortex. **A.** Principle of the magnetic pincher experiment in epithelium. Two super-paramagnetic beads were internalized by two neighboring MDCK epithelial cells sandwiching the intercellular contact. An external uniform magnetic field *B* generated an attraction force *F* between the beads. Beads compressed the two cortices from an unloaded thickness 2*h*_0_ to 2*h*. Both cortices were assumed to contribute equally and the unloaded thickness of a single cortex to be *h*_0_. The estimated thickness *h*_0,p_ and the elastic modulus *E* (assumed equal in both cortices) were obtained from the fit of compression curve. **B**. Typical compression-relaxation curve. The compression part was fitted with the Chadwick model where *R* is the bead radius, *δ* is the indentation and *k* is the number of probed cortices (*k* = 1 for isolated cell and *k* = 2 for epithelium). Relaxation displayed a typical hysteresis. **C**. Representative images of the magnetic pincher experiment. Blue arrows show the orientation of the magnetic field. White arrows highlight the pair of beads compressing the cortex in the epithelium condition. **D**. Single cortex thickness *h*_0,p_ as a function of cell culture condition. **E**. Elastic modulus *E* as a function of cell culture condition. In D-E, significance was evaluated with a Welch ANOVA and Games-Howell post-hoc test. **F**. Correlation between the elastic modulus *E* and the cortex thickness *h*_0,p_. Dashed line is the standardized major axis regression line. **G**. Correlation between cortex thickness *h*_0,p_ in the epithelium condition and the local cell density. **H**. Correlation between the elastic modulus *E* in the epithelium condition and the local cell density. In G-H, the dashed lines are the least squares regression lines. In F-H, the significance of the correlation was evaluated with a t-test on the Pearson correlation coefficient. In D-H, the sample sizes are: *n*_unconstrained isolated cell_ = 30, *n*_micropatterned isolated cell_ = 31 and *n*_epithelium_ = 72, from 3 independent replications indicated by the color of the dots in D-E. **I**. Representative images of the magnetic pincher experiment in a cell doublet. Blue arrows show the orientation of the magnetic field. White arrows highlight the pair of beads compressing the cortex. The schematic defines the free and the adhesion regions. **J**. Single cortex thickness *h*_0,p_ in cell doublets. **K**. Elastic modulus *E* in cell doublets. In J-K, significance was evaluated with a Welch t-test, and sample sizes were: *n*_free_ = 58 and *n*_adhesion_ = 36, from 6 independent replications indicated by the color of the dots. On this figure, each point represents an individual pinching event on a cell or pair of cells (an event was an average of 6 cycles of compression). Significance is indicated with the following convention: * p<0.05, ** p<0.01 and *** p<0.001.

We compared the mechanics of isolated MDCK cells seeded for 4h with fully confluent MDCK epithelia grown overnight on glass coverslips (**Fig. 1C**). Isolated cells were either unconstrained and spread freely on the coverslip, or seeded on 20 µm-diameter micropatterned disks of fibronectin to normalize their shape^31^. Cortex thickness *h*_0,p_ was similar in unconstrained isolated cells (431 ± 36 nm) and in micropatterned cells (435 ± 30 nm) (**Fig. 1D**) revealing a negligible influence of the substrate’s geometry and coating. These values are in the typical range of thickness measured by magnetic pincher^23^ and optical methods^34,35^ in various cell types. Remarkably, the thickness of the cortex *h*_0,p_ at intercellular contacts in the epithelium was approximatively half (204 ± 19 nm) that of isolated cells. The elastic moduli *E* of the cortex of unconstrained or micropatterned isolated cells were statistically indistinguishable (7.7 ± 1.4 kPa and 4.8 ± 0.6 kPa respectively) (**Fig. 1E**) and in the typical range of that in other cell types^23^. In contrast, the elastic modulus of the cortex at intercellular contacts in the epithelium was much higher (18.0 ± 1.9 kPa).

As previously reported^23^, the cortex thickness *h*_0,p_ and the elastic modulus *E* were related by a power law (**Fig. 1F**). The exponent fell close to -2 for isolated cells (-2.03 ± 0.70 for unconstrained cell and -2.29 ± 0.39 for micropatterned cells), slightly less negative than the previously reported exponent of -2.79 ± 0.58 in isolated MDCK cells^23^. Remarkably, this power law still held in the epithelium, but its exponent was closer to zero (-1.23 ± 0.30). Moreover, the power law explained a lower fraction of the *h*_0,p_ − *E* relationship (R^2^=0.16) than for isolated cells (R^2^=0.41 for unconstrained and R^2^=0.53 for micropatterned isolated cells). Furthermore, we monitored the temporal fluctuations of *h*_0,p_ and found that they were correlated with the median *h*_0,p_, as previously reported^30^ (**Fig. S1D**). This support that the cortex obeys the same coarse-grained physics whether at intercellular contacts or not, albeit with substantially different mechanical properties.

Next, we wondered how those properties related to cell size and shape, both influenced by cell contractility^36–38^. In isolated cells, *h*_0,p_ and *E* displayed a modest but significant correlation with the cell cross-section area (**Fig. S1E-F**). Moreover, *h*_0,p_ and *E* also exhibited a modest correlation with the circularity of micropatterned cells whose variability arises from partial spreading while unconstrained cells have no significant correlations (**Fig. S1G-H**). However, in confluent epithelia, neither *h*_0,p_ nor *E* correlated with cell density (**Fig. 1G-H**). Moreover, neither *h*_0,p_ nor *E* correlated with the average circularity of the cell pair sharing the probed intercellular contact (**Fig. S1I-J**). In summary, while cortex mechanics slightly depends on the size and shape of isolated cells, it becomes largely insensitive to them within the epithelium.

To further investigate the transition in cortex mechanics between isolated cells and the epithelium, we used cell doublets as a minimal model in which only two cells share a contact and each cell displays a free surface (**Fig. 1I**). We found that the cortex thickness at free surfaces was significantly thicker (330 ± 23 nm) than at the contact (226 ± 28 nm) (**Fig. 1J**). Both values lied within the range bounded by the thickness of isolated and epithelial cells (Fig. 1D), suggesting that intercellular adhesion act at a distance such as to thin the cortex at the free surface too, thereby synergizing their effects within a confluent epithelium to minimize cortex thickness across all contacts. Furthermore, we found that the cortex at the free surface in a doublet was stiffer than in isolated cells (**Fig. 1D**), and as stiff (37.9 ± 4.7 kPa) as at the contact of the doublet (39.6 ± 4.1 kPa) (**Fig. 1K**). This is again consistent with an effect at a distance of intercellular adhesion on cortex mechanics, even more pronounced for the elastic modulus on *E* than for the cortex thickness *h*_0,p_.

In summary, cortex mechanics change abruptly: thinning and stiffening from the first intercellular contact and then remaining largely independent of cell density at confluence. This stiffening is reminiscent of the transition of elastic modulus in *in vitro* reconstituted actin gels as a function of their crosslinkers density and actin concentration^21^.

### The mechanical transition of the cortex at intercellular contacts is mediated by the cadherin-catenin complex

We wondered whether the mechanical transition at intercellular contacts relied on specific CAMs or simply neighboring cell surface apposition. Major CAMs in MDCK, including cadherins, are Ca^2+^-dependent. Furthermore, prolonged Ca^2+^ depletion also disrupts Ca^2+^-independent adhesion complexes in MDCK^39^. Therefore, we interfered with CAM function using EGTA to chelate Ca^2+^ (**Fig. 2A**). In isolated cells, magnetic pincher compression revealed that Ca^2+^ chelation had no effect on the cortex thickness (**Fig. 2C**) nor the elastic modulus (**Fig. 2D**). In confluent epithelia, Ca^2+^ chelation induced cell rounding but preserved cell surface apposition between neighboring cells (**Fig. 2B**). There, it increased the cortex thickness to an intermediate level between that in untreated epithelium and in isolated cells (**Fig. 2C**) and decreased the elastic modulus to a level statistically indistinguishable from that in isolated cells (**Fig. 2D**). Hence, Ca^2+^ chelation reverts the cortex mechanics of cells in the epithelium towards that of isolated cells. This result demonstrates that a simple surface apposition is not sufficient to trigger the mechanical transition of the cortex and supports that Ca^2+^-dependent adhesion or Ca^2+^-dependent signalling is required.

**Fig. 2.**
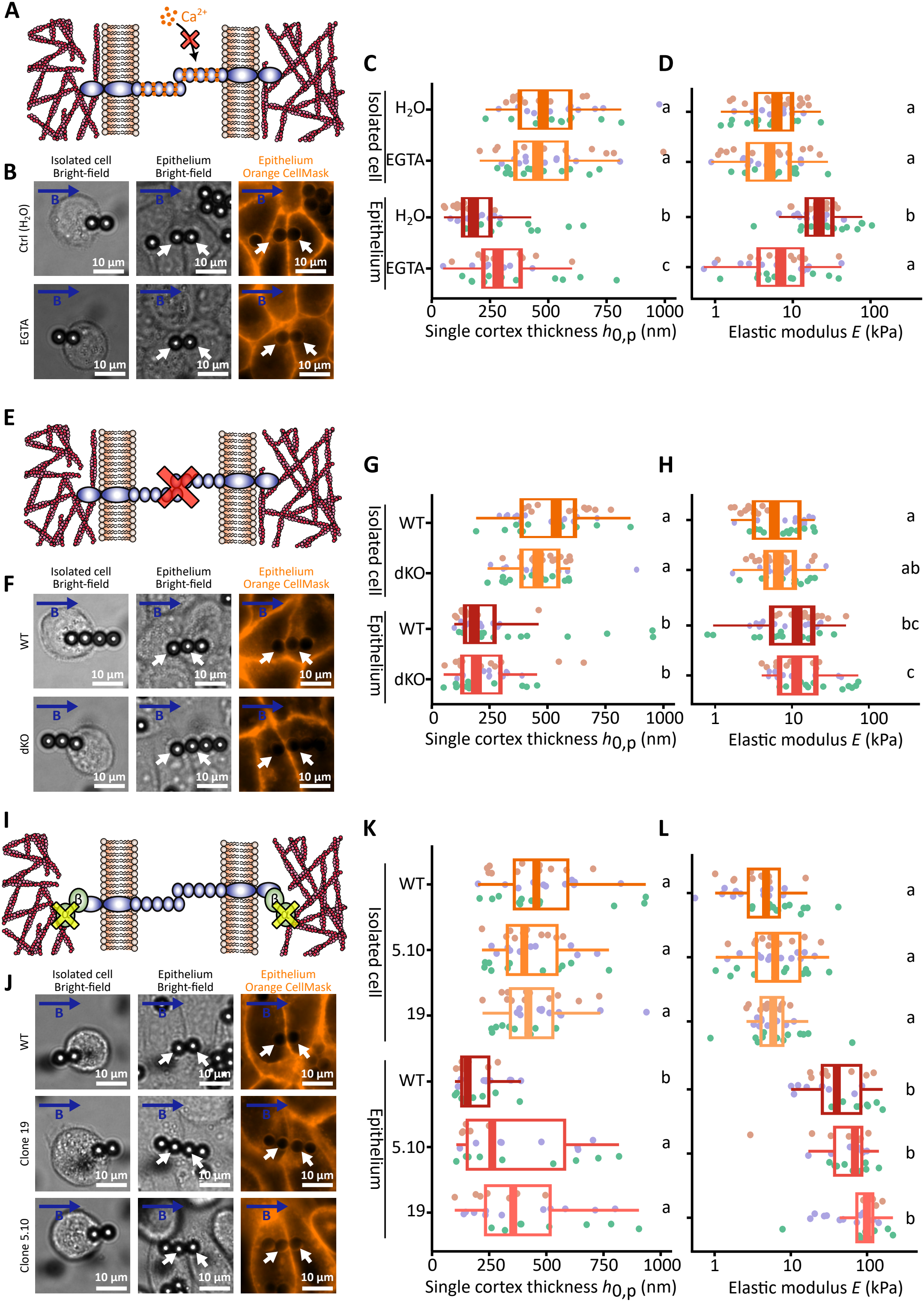
The mechanical transition in the actin cortex depends on functional cadherin-catenin complexes. **A.** Several CAMs are Ca^2+^-dependent. Ca^2+^ chelation disrupts cell-cell junctions. **B**. Representative images of the magnetic pincher experiment with Ca^2+^ chelation. Blue arrows show the orientation of the magnetic field. White arrows highlight pairs of beads compressing the cortex in the epithelium condition. **C**. Single cortex thickness with and without Ca^2+^ chelation. **D**. Elastic modulus with and without Ca^2+^ chelation. In C-D, the sample sizes were: *n*_isolated cell,ctrl_ = 40, *n*_isolated cell,EGTA_ = 41, *n*_epithelium,ctrl_ = 38 and *n*_epithelium,EGTA_ = 34, from 3 independent replications indicated by the color of the dots. In C-D, significance was evaluated with a Welch ANOVA and Games-Howell post-hoc test. **E**. Double KO (dKO) of E-cadherin and cadherin-6. **F**. Representative images of the magnetic pincher experiment with cadherin dKO cells. Blue arrows show the orientation of the magnetic field. White arrows highlight pairs of beads compressing the cortex in the epithelium conditions. **G**. Single cortex thickness in WT and dKO cells. **H**. Elastic modulus in WT and dKO cells. In G-H, the sample sizes are: *n*_isolated cell,WT_ = 41, *n*_isolated cell,dKO_ = 40, *n*_epithelium,WT_ = 40 and *n*_epithelium,dKO_ = 38, from 3 independent replications indicated by the color of the dots. In G-H, significance was evaluated with a Welch ANOVA and Games-Howell post-hoc test. **I**. KO/truncation of α-E-catenin. **J**. Representative images of the magnetic pincher experiment with α-E-catenin KO/truncated cells. Blue arrows show the orientation of the magnetic field. White arrows highlight pairs of beads compressing the cortex in the epithelium conditions. **K**. Single cortex thickness for WT and two α-E-catenin KO/truncated clones. **L**. Elastic modulus of WT and two α-E-catenin KO/truncated clones. In K-L, the sample sizes are: *n*_isolated cell, WT_ = 36, *n*_isolated cell,5.10_ = 34, *n*_isolated cell,19_ = 36, *n*_epithelium,WT_ = 27, *n*_epithelium,5.10_ = 25 and *n*_epithelium,19_ = 29, from 3 independent replications indicated by the color of the dots. In K-L, significance was evaluated with a Kruskal-Wallis test and a Dunn *post-hoc* test with Holm-Bonferroni correction. Isolated cells were seeded on 20 µm-diameter fibronectin-coated, micropatterned disks. On this figure, each point represents an individual pinching event on a cell or pair of cells (an event averages 6 cycles of compression). On this figure, p-values are reported under the Compact Letter Display format: conditions sharing a common letter are not significantly different at the 5% level of significance.

We then sought to identify the specific CAMs involved. E-cadherin, and to a lesser extent cadherin-6, are the most abundant Ca^2+^-dependent CAMs in MDCK cells and are physically connected to the actin cortex within AJs^40,41^. In isolated cells, a double KO (dKO) of these cadherins^41^ did not alter *h*_0,p_ or *E* compared to WT cells (**Fig. 2E-F**). In the epithelium, the dKO cells did not exhibit visible changes in morphology or in their intercellular contacts by phase contrast (**Fig. S2A**). Furthermore, the dKO cells displayed similar *h*_0,p_ and *E* as in WT cells in this condition too (**Fig. 2G-H**). This is consistent with E-cadherin being dispensable for the maintenance of intercellular contacts^42^ and supports that one or some of the ~20 other lowly expressed cadherins compensate for this loss, as seen in other contexts^43^.

To disrupt the connection of the cortex to all cadherin types at once, we relied on the perturbation of α-E-catenin (*CTNNA1* gene), the only α-catenin that connects cadherin/β-catenin complexes to F-actin in MDCK cells. α-E-catenin depletion disrupts AJs^42,44^ and weakens adhesion energy^45^ (**Fig. 2I and S2B**). We used a CRISPR-Cas9 MDCK clone expressing a truncated C-terminal α-E-catenin including the F-Actin Binding Domain (FABD) but lacking the N-terminal β-catenin-binding domain^46^, named clone 5.10, and a full KO clone, named clone 19 (**Fig. S2B**). The clone 5.10 allows to control for the cytosolic, AJ-independent roles of α-E-catenin^44^. In isolated cells, both clones exhibited similar cortex thickness and elastic modulus as the WT (**Fig. 2K-L**). In the epithelium, both clones had perturbed intercellular contacts as seen by phase-contrast microscopy (**Fig. S2C**) but still exhibited local intercellular contacts that could be probed with the magnetic pincher (**Fig. 2J**). There, both clones exhibited larger cortex thickness than the WT and similar to that in isolated cells (**Fig. 2K**). However, their elastic modulus was not significantly different from that of the WT (**Fig. 2L**). The similar behavior of the two clones and the limitation of their effect to the epithelium demonstrates that it is specific of the interaction of α-E-catenin with AJs in the process of intercellular adhesion. Moreover, the modification of the cortex thickness but not of its elastic modulus indicates that independent control of the two properties is possible.

Therefore, we sought other molecular players that could regulate cortex elasticity specifically in the epithelium but not in isolated cells. Arp2/3 appeared as an appealing candidate since it increases the elastic modulus of *in vitro* constituted actin gels^47^ and its pharmacological inhibition has no effect on the thickness or on elastic modulus of the cortex in isolated cells^23,24,30^. We inhibited Arp2/3 mediated actin-branching with CK-666 (**Fig. S2D**). In agreement with the literature, the drug had no significant effect on the cortex thickness or its elastic modulus in isolated cells (**Fig. S2F-G**). In epithelia, interfering with Arp2/3 complex can generate hernia at intercellular contacts^48^, but other regions within contacts can still be probed using the magnetic pincher (**Fig. S2E**). However, Arp2/3 inhibition had also no effect on cortex thickness or stiffness there (**Fig. S2F-G**).

Because the cell cortex exhibits a stress-stiffening behaviour^23^, we wondered if a NMII-driven cortical stress could explain the higher elastic modulus in the epithelium. To test this hypothesis, we used the ROCK inhibitor Y-27632 to inhibit myosin contractility (**Fig. S2H-I**). As previously reported on fibroblasts^23^, Y-27632 did not significantly decrease the cortex thickness in isolated cells but it did in the epithelium (**Fig. S2J**). However, the drug had no effect on the elastic modulus, whether in isolated cell or in the epithelium (**Fig. S2K**).

Taken together, these results demonstrate that the mechanical transition of the actin cortex upon intercellular adhesion is in part mediated by the cadherin-catenin complex and does not substantially involve actin branching or acto-myosin contractility.

### Thinner and stiffer cortices are denser

Denser materials are usually stiffer. For a cellular solid, in which filaments bend between contact points, the elastic modulus *E* scales quadratically with the relative density *ρ*^49^: *E* ∼ *ρ*^2^. Vermeil *et al*. recently showed that the cortex of isolated cells behaves as such a cellular solid in which the cortical F-actin quantity *Q* remains roughly constant^23^:

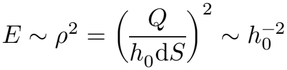

We wondered if such variation in density at constant actin quantity could also explain the transition in stiffness and thickness upon intercellular adhesion. We measured actin quantity and thickness simultaneously by AiryScan microscopy on fluorescent F-actin probes, using the full-width half-maximum (FWHM) as an asymptotically unbiased estimate of the cortex thickness (**Text SM1, Fig. 3A**). The FWHM estimate, with an AiryScan PSF of 159 nm, has a bias of less than 10% for 200 nm-thick cortex and becomes negligible for cortex thicker than 300 nm, well below the typical 400 nm thickness measured by magnetic pincher (**Fig. 3B**). From the FWHM estimate, we can compute a single cortex thickness measured by fluorescence microscopy *h*_0,f_ (**Fig. 3A**). Furthermore, we computed an apparent actin density 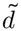as 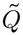/FWHM where 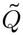 is the integrated fluorescence intensity of the F-actin probe along the background-subtracted intensity profile orthogonal to the cortex (**Fig. 3A**) and is proportional to the actin quantity *Q*.

**Fig. 3.**
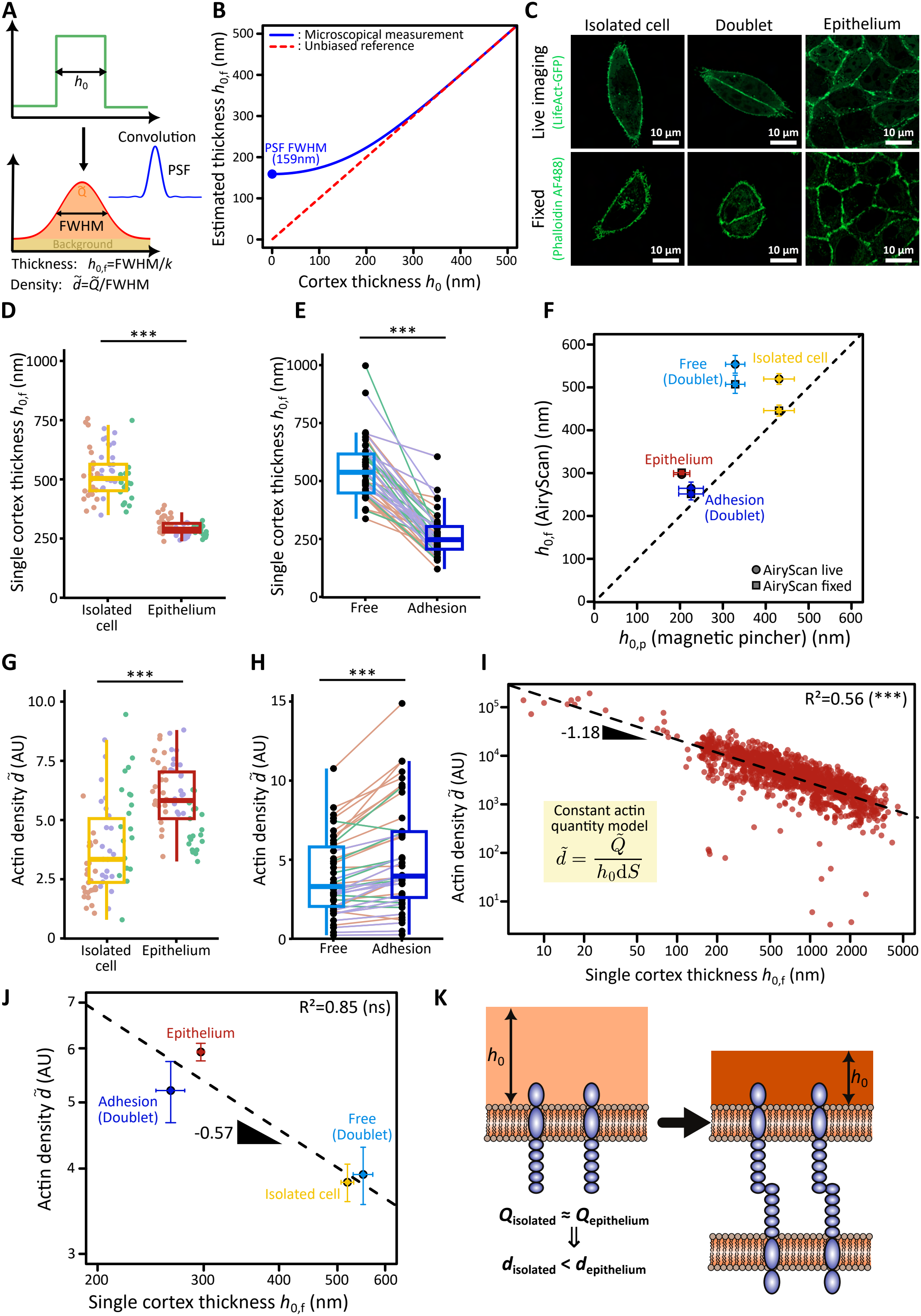
Variations of stiffness and thickness at intercellular contacts rely on a densification of the actin cortex with fixed actin quantity. **A.** Principle of the optical cortex thickness measurement. A cortex modelled by a rectangular function of thickness *h*_0_ is imaged as an intensity profile convolved by the PSF. The FWHM of the resultant profile is an asymptotically unbiased estimate of *h*_0_. Hence the single cortex thickness is estimated by *h*_0,f_ = FWHM/*k* with *k* is the number of probed cortices (*k* = 1 for isolated cell and *k* = 2 for epithelium). The actin density 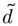 is defined as 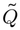/FWHM with 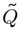 the actin quantity (area under the curve after background subtraction). **B**. Bias of *h*_0,f_ (i.e. the FWHM estimate) as a function of *h*_0_. The red curve is the unbiased reference while the blue curve is the expected experimental curve. The blue curve depends on the PSF resolution (FWHM) measured on 175 nm-diameter beads on a AiryScan microscope. **C**. Representative images of MDCK cells either imaged live with a Lifeact-GFP reporter or fixed and stained with phalloidin AlexaFluor 488. **D**. Single cortex optical thickness measured in live cells. **E**. Single cortex optical thickness measured in live cell doublets. Values in the free regions were averaged over the two cells. **F**. Agreement between optical (AiryScan) and mechanical (magnetic pincher) measurements of the cortex thickness. Optical measurements in live cells are depicted with circles, while fixed measurements are depicted with squares. Dashed line is the reference of perfect agreement. Data are plotted as averages per condition ± SEM. **G**. Cortex density measured in live cells. **H**. Cortex density measured in live cell doublets. Values in the free regions were averaged over the two cells. In D and G, the significance was evaluated with a Welch t-test. In E-H, the significance was evaluated using a paired t-test. In D-E and G-H, samples sizes are: *n*_isolated cell_ = 66, *n*_epithelium_ = 65 and *n*_doublet_ = 42, from 3 independent replications indicated by the color of the dots. Each point is a cell (for isolated cell), a pair of cells (doublet) or an average by field of view (epithelium). **I**. Typical correlation for an isolated cell in an epithelium between the local optical cortex thickness and the local actin density. Each point corresponds to an evaluation of thickness and density on small portion of cortex surface *dS* at a given position along cortex perimeter. The set of points corresponds to all positions along the perimeter of the cell. The correlation, with a slope close to -1, suggests that the actin quantity *Q* is constant. **J**. Correlation between actin density and the optical cortex thickness at the condition average-level. Data are plotted as averages per condition ± SEM. Dashed line is the least squares regression line. In I and J, the dashed lines are the standardized major axis regression lines. In I and J, the significance of the correlation was evaluated with a t-test on the Pearson correlation coefficient. **K**. In a model where actin quantity *Q* is constant, the decrease in thickness observed at intercellular contacts correlates with a denser cortex. Denser materials are typically stiffer, explaining the change in the elastic modulus. Purple transmembrane proteins represent CAMs such as E-cadherin. On this figure, significance is indicated with the following convention: ns p>0.05, * p<0.05, ** p<0.01 and *** p<0.001.

We compared isolated cells, doublets and epithelia in live samples with Lifeact-GFP (**Fig. 3C**). In both isolated cells and epithelia, the cortex thickness varied substantially along the cell perimeter (**Fig. S3B**). The amplitude of these variations correlated well with the median thickness (**Fig. S3C**). The same correlation for temporal fluctuations with the magnetic pincher^30^ (**Fig. S1D**) suggests that the spatial variations observed by microscopy reflect the temporal fluctuations measured with the magnetic pincher, as in ergodic systems.

The median cell cortex thickness confirmed magnetic pincher results: isolated cells had a thicker cortex than in the epithelium (**Fig. 3D**). Similarly, in cell doublets, the cortex at the free surface was thicker than that at the contact. The same result held for fixed samples stained with phalloidin-AF488 (**Fig. S3D-E**). For condition averages, fluorescence- and pincher-based thickness measurements were in good agreement (**Fig. 3F and Text SM1**).

Furthermore, we found that the cortex was denser in the epithelium than in isolated cells, in live samples (**Fig. 3G, S3F**). Consistently, the cortex was also denser at the intercellular contact in doublets than at the free surface, whether live or fixed (**Fig. 3H, S3F**). To test whether the cortex thickness *h*_0_ and its actin density *d* are tied by constant actin quantity, i.e.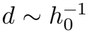, we assessed the correlation between local cortex thickness and local actin density along the cell perimeter (**Fig. 3I**). The exponent of the power law 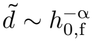 ranged between -1 and -1.30 with a coefficient of determination between 0.25 and 0.75 (**Fig. S3G, H**). A similar correlation held at the population level with a coefficient of determination of R^2^=0.32 and an exponent of -1.58 ± 0.19 (**Fig. S3I**). Similarly, the correlation across conditions was high (R^2^=0.85, even though the limited number of conditions prevented the conventional significance threshold from being reached) with an exponent of -0.57 ± 0.15 (**Fig. 3J**). This analysis supports that the differences in density with substantial quantity conservation are the primary explanation for the differences in cortex thickness and elasticity.

Taken together, these data show that intercellular adhesion exploits the same constraint linking stiffness to thickness as in isolated cells (**Fig. 3K**).

### Cortex actin turnover is conserved upon intercellular adhesion

The conservation of cortical F-actin quantity explains why thicker cortices are softer, owing to a decrease in cortical F-actin density. Besides, hydrodynamic models of the actin cortex propose that its thickness is primarily set by the balance between polymerization velocity and depolymerization rate of F-actin in networks whose architecture is conserved^50,51,30^ (**Fig. 4A**). This polymerization-depolymerization balance contributes to the turnover apparent in FRAP experiments^52^. Thus, we performed FRAP experiments on cells transfected with the calponin homology domain of utrophin fused to eGFP (GFP-UtrCH)^53^, whose high affinity for F-actin makes it a good proxy for the F-actin turnover (K_d_=19.2 µM)^54^ (**Fig. 4B,C Movie S1**,**2**). We found that the recovery time τ of GFP-UtrCH in isolated cells (10.73 ± 0.92 s) was statistically indistinguishable from that in the epithelium (11.42 ± 0.48 s) (**Fig. 4D-E**). Furthermore, no significant difference in the immobile fraction was observed (**Fig. 4F**). Consistently, τ and the immobile fraction of GFP-UtrCH were statistically similar at the free surface and at the intercellular contact of a cell doublet (**Fig. 4G-J, Movie S3**).

**Fig. 4.**
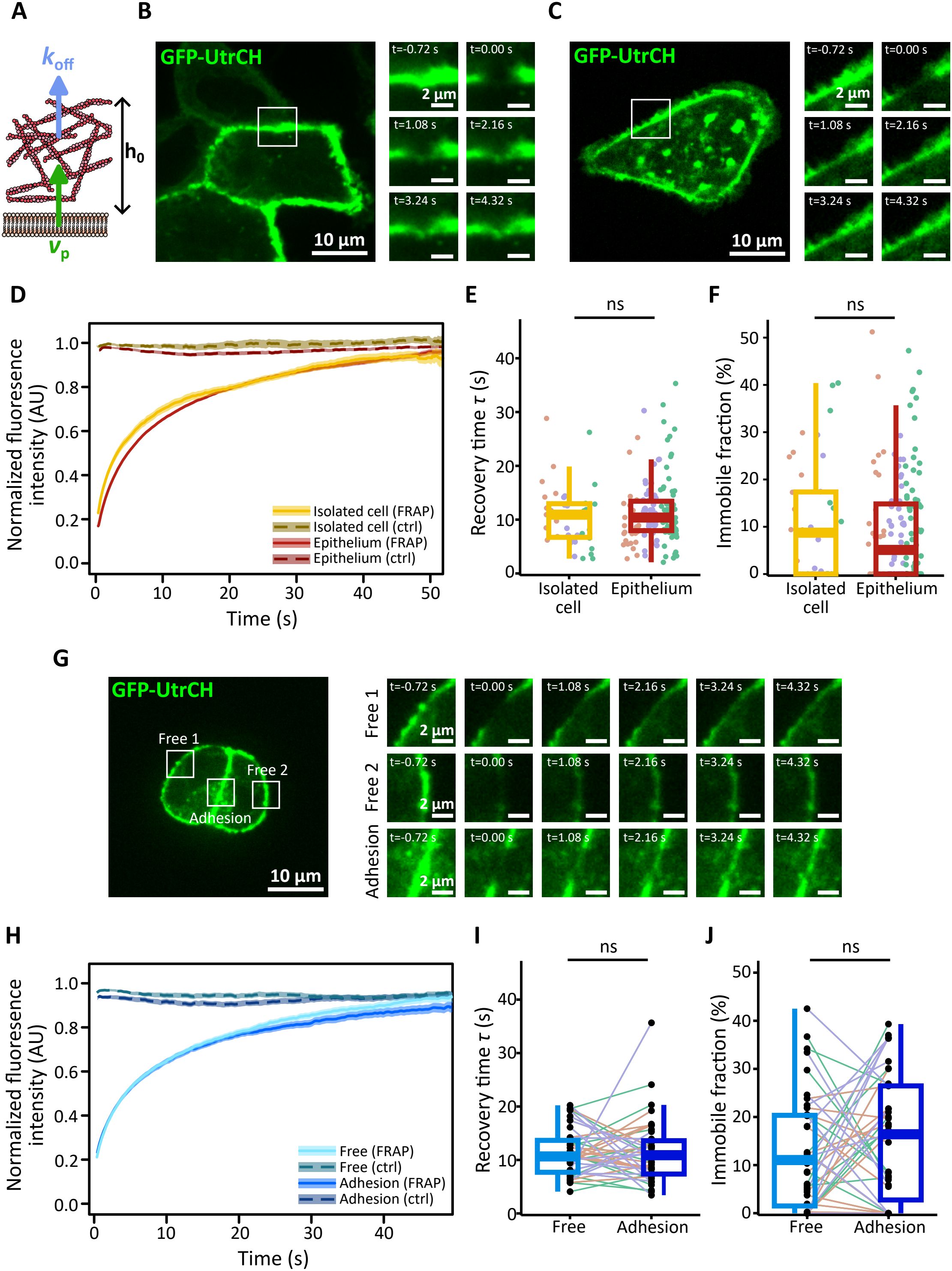
Intercellular adhesion does not change actin turn-over. **A.** Minimal model of the actin cortex where its thickness *h*_0_ depends on F-actin polymerization velocity *v*_p_ and depolymerization rate *k*_off_ . **B**. Representative image of a GFP-UtrCH transfected cell in an epithelium. Inset shows the bleached region. Cortex is photo-bleached at *t* = 0. **C**. Representative image of an isolated GFP-UtrCH transfected cell. Inset shows the bleached region. Cortex is photo-bleached at *t* = 0. **D**. Averaged FRAP recovery curves. Fluorescence intensity was normalized to 1 on the pre-bleach frame. Ctrl curves correspond to unbleached regions in the cortex. Lines are averages and shades correspond to the SEM. **E**. Typical recovery time *τ* per cell. **F**. Immobile fraction per cell. In D-F, sample sizes were: *n*_isolated cell_ = 39 and *n*_epithelium_ = 149, from 3 independent replications indicated by the color of the dots. In E-F, the significance was evaluated with a Welch t-test. **G**. Representative image of a GFP-UtrCH transfected doublet. Inset shows the bleached regions; each doublet is photo-bleached at *t* = 0. **H**. Averaged FRAP recovery curves. Fluorescence intensity is normalized to 1 on the pre-bleach frame. Ctrl curves correspond to unbleached regions in the cortex. Lines are averages and shades correspond to the SEM. **I**. Typical recovery time *τ* per doublet. The values in the free region are averages over the two cells. **J**. Immobile fraction per doublet. The two measurements in the free regions were averaged. In H-J, sample size is: *n*_doublet_ = 39, from 3 independent replications indicated by the color of the dots. In I-J, the significance was evaluated with a Welch t-test. Significance is indicated with the following convention: ns p>0.05, * p<0.05, ** p<0.01 and *** p<0.001. On this figure, individual recovery curves were fitted with a one-phase association model (**see methods**).

While our measurements are consistent with previously reported values using various reporters^55–57^, we suspected that the unbinding of the GFP-UtrCH probe from F-actin might mask subtle differences in turnover rate. To circumvent this limitation, we repeated our FRAP experiments with the GFP-tagged actin-binding Affimer Af7^58^ (**Fig. S4A-B, Movie S4-5**), whose affinity for F-actin (K_d_=0.6 µM) is higher than that of utrophin^54^. As expected, we found that the recovery time τ of Af7 was longer than that of GFP-UtrCH, but remained statistically indistinguishable between conditions (16.18 ± 1.10 s in isolated cells and 14.32 ± 0.50 s in the epithelium) (**Fig. S4C-D**). Similarly, the immobile fraction of Af7 was comparable to that of GFP-UtrCH and statistically indistinguishable between conditions (**Fig. S4E**). The same conclusion held in doublets (**Fig. S4F-I, Movie S6**).

These results support that in addition to the conservation of cortical actin quantity, cortical actin turnover rate is conserved while its thickness varies. Additionally, this suggests that thickness changes result from changes in the network architecture as it gets denser and stiffer upon intercellular adhesion.

### Intercellular adhesion triggers actin cortex architectural re-organization

We next sought to assess changes in cortex architecture upon intercellular adhesion. To address this, we relied on polarization-resolved fluorescence microscopy, which images the orientation of fluorescent probes as a proxy for that of the molecular structures they are rigidly bound to, in this case F-actin^59,58^ (**Fig. 5A**). The method yields a mean orientation *ρ* and an angular disorder *ψ* for every pixel (**Fig. 5A**). The angle *ψ* is the angular aperture explored by all dipoles and reflects the contributions of the F-actin network disorder and the mobility (angular fluctuations) of the probe itself. The latter contribution amounts to a constant offset on *ψ*.

**Fig. 5.**
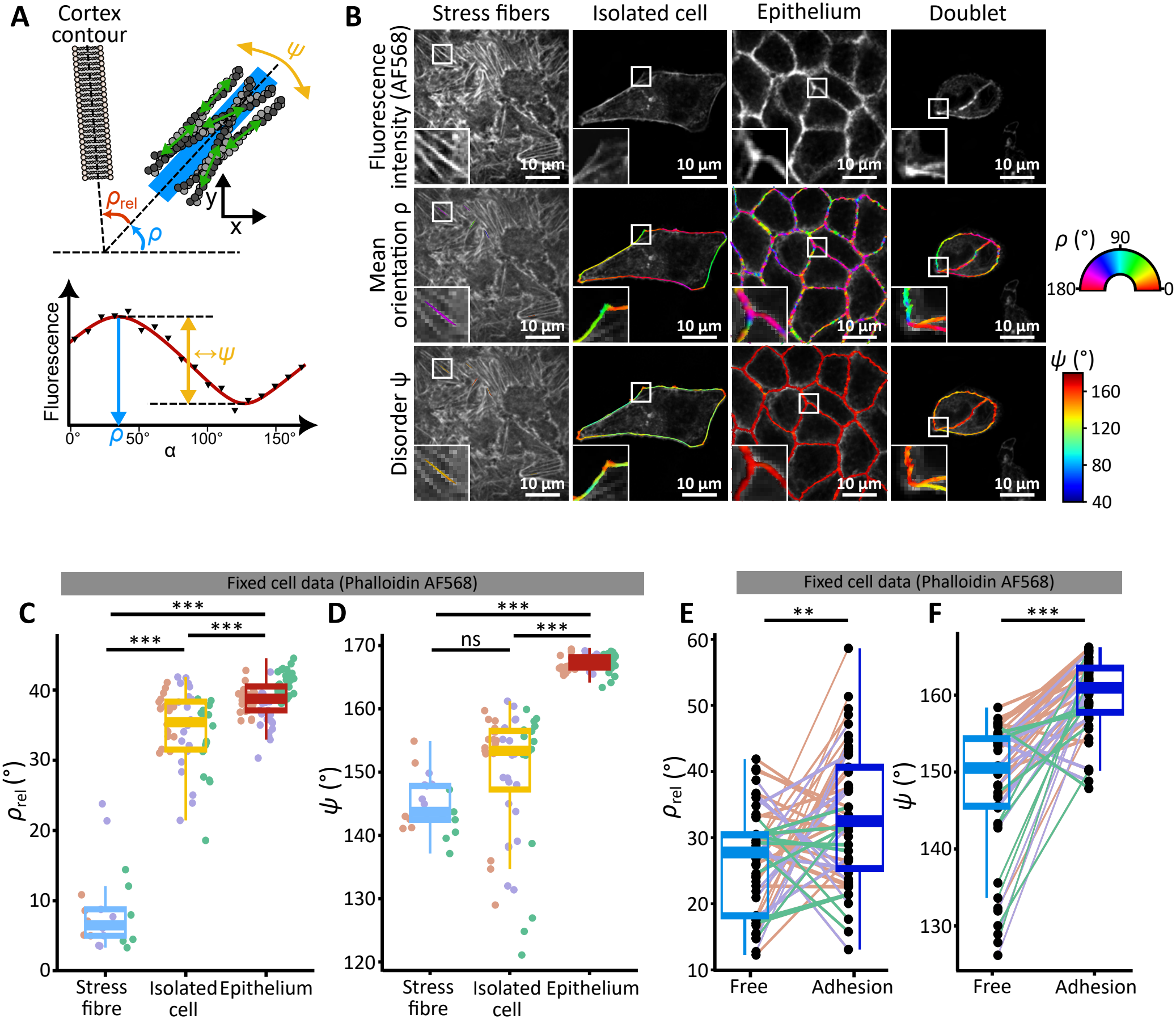
Intercellular adhesion triggers an architectural remodelling of the actin cortex. **A.** Principle of polarization-resolved microscopy (polarimetry). F-actin is stained with fluorophores whose dipoles are depicted with green double arrows. The angle ψ is the angular aperture explored by all dipoles in a pixel, interpreted as local F-actin disorder. The angle ρ is the mean orientation of the dipoles, which is the mean orientation of the actin filament for fluorescent probes with a dipole along the actin filament axis. The mean orientation was converted to mean orientation relative to a reference ρ_rel_, here the tangent to the cortex contour (see **methods**). The sample was excited with a polarized light source going successively through 18 polarization angles α. The resultant fluorescence modulation (triangles) was fitted with a Fourier series (red line). The maximum of the curve gives the mean orientation ρ while the amplitude of the modulation is related to ψ (the stronger the modulation, the lower the ψ). **B**. Representative polarimetry measurements of fixed cells stained with phalloidin AlexaFluor 568 whose dipoles are parallel to the actin filament axis. The first row depicts the total intensity (sum over 18 polarization angles). The second row depicts sticks whose colors and orientations indicate the mean orientation ρ, superimposed on intensity images. The third row depicts sticks whose colors indicate the disorder ψ and whose orientations indicate the mean orientation ρ, superimposed on intensity images. **C**. Stress fiber and cortical actin (for isolated cells and in epithelium conditions) mean orientation relative to the ROI axis (stress fiber axis or tangent to the cortex contour (see **methods**)) for isolated and epithelium conditions). Data from Phalloidin AlexaFluor 568 stained fixed samples. **D**. Stress fiber and cortical actin (for isolated cells and in epithelium conditions) disorder. Data from Phalloidin AlexaFluor 568 stained fixed. In C-D, Sample sizes were: *n*_stress fiber_ = 21, *n*_isolated cell_ = 56 and *n*_epithelium_ = 76, from 3 independent replications indicated by the color of the dots. In C-D, the significance was evaluated with a Kruskal-Wallis test and a Dunn *post hoc* test with Holm-Bonferroni correction. **E**. Cortical actin mean orientation relative to the ROI axis (tangent to the cortex contour (see **methods**)) in doublets. Data from Phalloidin AlexaFluor 568 stained fixed samples. The values in the free region were averaged over the two cells. **F**. Cortical actin disorder in doublets. Data from Phalloidin AlexaFluor 568 stained fixed samples. The two measurements in the free regions were averaged. In E-F, sample size is: *n*_doublet_ = 49, from 3 independent replications indicated by the color of the dots. In E-F, the significance was evaluated with a paired t-test. In C-F, each point is a cell (for isolated cell), a pair of cells (doublet) or an average of all cells in the field of view (epithelium). Significance is indicated with the following convention: ns p>0.05, * p<0.05, ** p<0.01 and *** p<0.001.

We measured the mean orientation and angular disorder in the cortex of fixed cells stained with phalloidin AlexaFluor 568, using ventral stress fibers as a reference for highly linear and well-ordered actin structures (**Fig. 5B**). In isolated cells, in the epithelia or cell doublets, the mean orientation of F-actin followed that of the cortex, as already observed in Drosophila epithelia^58^. Thus, we defined *ρ*_rel_ as the mean orientation of F-actin relative to the cortex contour for measurements at the cortex, and relative to the stress fiber axis for measurements in stress fibers (**Fig. 5A**). As expected, *ρ*_*rel*_ was low in stress fibers, reflecting that F-actin aligned well on average along the fiber (**Fig. 5C**). Furthermore, the angular disorder *ψ* reached the lower bound of ~145° (**Fig. 5D**), reflecting the contribution of fluorophore wobbling around aligned F-actin helices^58^.

In both isolated cells and epithelia, actin filaments were much less aligned along the cortex than they were along stress fibers (**Fig. 5C**), and were also much more disordered than in stress fibers (**Fig. 5D**). Furthermore, actin filaments were less aligned along the cortex contour (*ρ*_rel_ =38.80 ± 0.31°) and less ordered (*ψ* =167.28 ± 0.14°) in the epithelium than in isolated cells (*ρ*_rel_ =34.51 ± 0.69° and *ψ* =149.86 ± 1.35°). Consistently, actin filaments were significantly less aligned along the cortex contour (**Fig. 5E**) and less ordered (**Fig. 5F**) at the intercellular contact of doublets than at their free surfaces.

To rule out potential fixation artefacts, we imaged live cells expressing various genetically encoded F-actin probes in which the GFP is rigidly fused to the actin binding domain^58^ (**Fig. S5A**). These probes may perturb actin dynamics in some cell types. Thus, we compared their effect on the cortex thickness with Lifeact-GFP as a reference (**Fig. S5B**), since it reported values close to that of phalloidin-stained fixed samples (**Fig. 3F**). The actin-binding Affimer-GFP fusion, Af7, gave the most similar thickness to the reference, and was chosen for subsequent experiments (**Fig. S5B**).

The higher rigidity of GFP in the Af7 fusion compared to phalloidin AlexaFluor 568^58^, enabled us to reach lower *ψ* values, as illustrated in stress fibers (~120°, **Fig. S5D**). In the cortex, the trends in mean orientation and angular disorder remained consistent regardless of the probe or whether samples were live or fixed: F-actin remained less aligned along the cortex (*ρ*_rel_ =36.52 ± 0.51°) and less ordered (*ψ* =147.42 ± 0.31°) in the epithelium than in isolated cells (*ρ*_rel_ =32.92 ± 0.52° and *ψ* =141.69 ± 0.97°) (**Fig. S5D**). Likewise, actin filaments were significantly less ordered at the contacts of doublets than at their free surfaces, but with similar alignment along the cortex contour (**Fig. S5E**).

Furthermore, z-stack measurements of fixed cells demonstrated that cortical F-actin architecture varied only weakly along the apico-basal axis except in the most basal part of the cells that contains stress fibers (**Fig. S5F and S5G**). This supports that the cortex architecture, and presumably its mechanical properties, are mostly homogenous across lateral cell surfaces in the epithelium. Of note, epithelia and isolated cells display different cortex architectures for any height, ruling out cell height differences as a substantial factor for changes in architecture upon intercellular adhesion.

Cell morphology is also susceptible to affect cortical architecture. Elongated contractile cells are expected to have a more organized actin cortex rich in stress fibers compared to round cells poorly adhesive without focal adhesions to pull on. To characterize how cell morphology relates to the architecture of the cortex, we examined F-actin alignment and order as a function of cell morphology, quantified by its circularity, and of the isolated or epithelial states by multiple linear regression. In fixed cells, the alignment of F-actin along the cortex contour *ρ*_rel_ and its disorder *ψ* depended on whether cells were isolated or in an epithelium, but not on their circularity (**Fig. S6A**,**B and table S1**,**2**) . Likewise in live cells, *ρ*_rel_ depended on whether cells were isolated or in epithelium, but not on their circularity (**Fig. S6C and table S3**). F-actin disorder *ψ* also depended on whether cells were isolated or in an epithelium, and an effect of circularity was visible in isolated cells (**Fig. S6D and table S4**). Indeed, isolated live cells adopt various morphologies, with most spread and elongated cells having well organized actin bundles, while circular cells have a more isotropic cortex. Taken together, these data support that differences between isolated cells and cells in the epithelium in cortical F-actin architecture arise independently of cell morphology.

Finally, we assessed the contribution of Arp2/3-mediated actin branching to the cortex architecture and only found a modest role (**Text SM2, Fig. S7**), in line with its limited impact on cortex mechanics (**Fig. S2D-G**).

Taken together, our results demonstrate the existence of an architectural re-organization upon intercellular adhesion, with actin filaments less aligned along the cortex contour and less ordered.

### Cortical actin reorganization upon adhesion requires cadherin complexes–F-actin connection

We hypothesized that if the mechanical transition induced by intercellular adhesion results from the transition in the architecture of cortical F-actin, the latter should be similarly impaired in α-E-catenin mutant clones 5.10 and 19. Because these cell lines have an altered epithelial morphology (**Fig. S2C**), we focused on regions of close apparent intercellular contacts in the epithelium condition (**Fig. 6A**). While F-actin organization in stress fibers was preserved, mutant cell lines had an altered cortical F-actin organization in the epithelium (**Fig. 6B-C**). The mean F-actin orientation relative to the cortex contour was significantly decreased in mutant cells compared to WT cells in the epithelium, and was statistically indistinguishable from that in isolated cells (**Fig. 6B**). Moreover, cortical F-actin was more ordered in mutant cells than in WT cells in the epithelium, although it did not reach the order of cortical F-actin in isolated cells (**Fig. 6C**). Interestingly, the clone 5.10 that expressed a truncated form of α-E-catenin lacking the β-catenin-binding domain was also significantly more disordered than the full KO clone 19 or the WT in isolated cells (**Fig. 6C**). This effect may be due to interactions involving the remaining middle (M) domain and FABD that are now constitutively enabled by the lack of inhibition from the N-terminus. For example, the M-domain of α-E-catenin could recruit vinculin^60^, an interaction which is allosterically inhibited by the N-terminus in the full-length protein^61,62^.

**Fig. 6.**
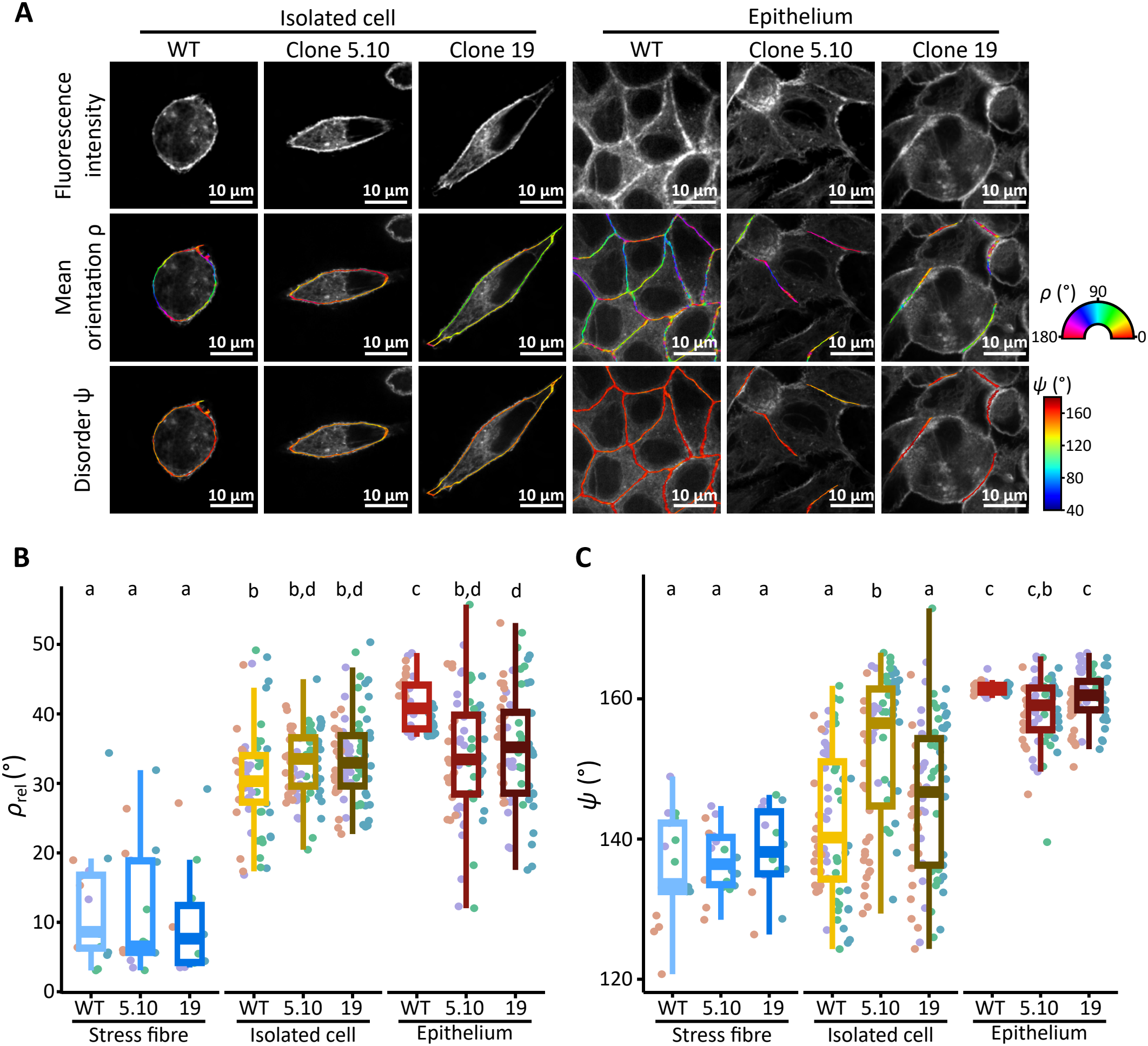
The architectural remodelling of the cortex at intercellular contacts relies on functional cadherin-catenin complexes. **A.** Representative polarimetry measurements of fixed cells stained with phalloidin AlexaFluor 568. The first row depicts the total intensity (sum over 18 polarization angles). The second row depicts sticks whose colors and orientations indicate the mean orientation ρ, superimposed on intensity images. The third row depicts sticks whose colors indicate the disorder ψ and whose orientations indicate the mean orientation ρ, superimposed on intensity images. **B**. Stress fiber and cortical actin (for isolated cells and in epithelium conditions) mean orientation relative to the ROI axis (stress fiber axis or tangent to the cortex contour (see **methods**) for isolated and epithelium conditions). Data from fixed phalloidin AlexaFluor 568 stained samples. **C**. Stress fiber and cortical actin (for isolated cells and in epithelium conditions) disorder. Data from fixed phalloidin AlexaFluor 568 stained samples. In B–C, for clone 5.10 and 19 in epithelium, only cell-cell contacts were analyzed. In B–C, sample sizes were: *n*_stress fiber,WT_ = 17, *n*_stress fiber,5.10_ = 18, *n*_stress fiber,19_ = 14, *n*_isolated cell,WT_ = 74, *n*_isolated cell,5.10_= 81, *n*_isolated cell,19_ = 76, *n*_epithelium,WT_ = 46, *n*_epithelium,5.10_ = 77 and *n*_epithelium,19_ = 72, from 4 independent replications (except for Epithelium WT condition that has 3 independent repetitions) indicated by the color of the dots. In B–C, the significance was evaluated with a Kruskal-Wallis test and Dunn *post hoc* test with Holm-Bonferroni correction. Each point is a stress fiber (for stress fiber), a cell (for isolated cell) or an average of all cells in the field of view(epithelium). On this figure, p-values are reported under the Compact Letter Display format: conditions sharing a common letter are not significantly different at the 5% level of significance.

Consistently, the α-E-catenin mutants abolished the difference in F-actin relative orientation and disorder between intercellular contacts and free surfaces in cell doublets (**Fig. S8A-G**).

Taken together, these results indicate that the disruption of the AJ-F-actin connection leads to a partial reversion of cortical actin architecture in the epithelium toward that in isolated cells, which is consistent with the partial reversion of cortex mechanics (**Fig. 2I-L**). Altogether, this supports that the transition in cortical mechanics arises from the transition in cortical architecture.

### The molecular architecture explains the mesoscopic mechanical properties of the actin cortex

To assess whether the mechanical properties of the cortex can be explained by its molecular organization, we expressed the cortex thickness *h*_0,p_ and elastic modulus *E* as a linear combination of *ρ*_rel_ and *ψ*:

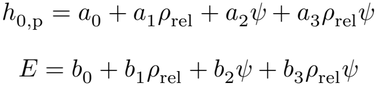

We fitted this model, using weighted least squares (WLS), on averages per condition (**Table S7**). Strikingly, WLS regressions explained the majority of the variance between conditions, with R^2^ = 0.80 for *h*_0,p_ (**Fig. 7A**) and R^2^ = 0.59 for *E* (**Fig. 7B**). Moreover, the observed R^2^ exceeded 98% of the R^2^ obtained under random permutations of the dependent variables (p<0.02) for both *h*_0,p_ and *E*. This analysis confirms that the strengths of the observed relationships are neither due to chance or overfitting. Additionally, we conducted a leave-one-out analysis on the R^2^ that ruled out a strong influence of any single outlier on the goodness-of-fit: R^2^ ranged from 0.69 to 0.83 for *h*_0,p_ and from 0.54 to 0.75 for *E*. Coefficients of the model represent the sensitivity of the mechanical parameters to the two architectural parameters (**Table S7**). In conclusion, this analysis reveals that mechanical parameters can be predicted from the molecular architecture.

**Fig. 7.**
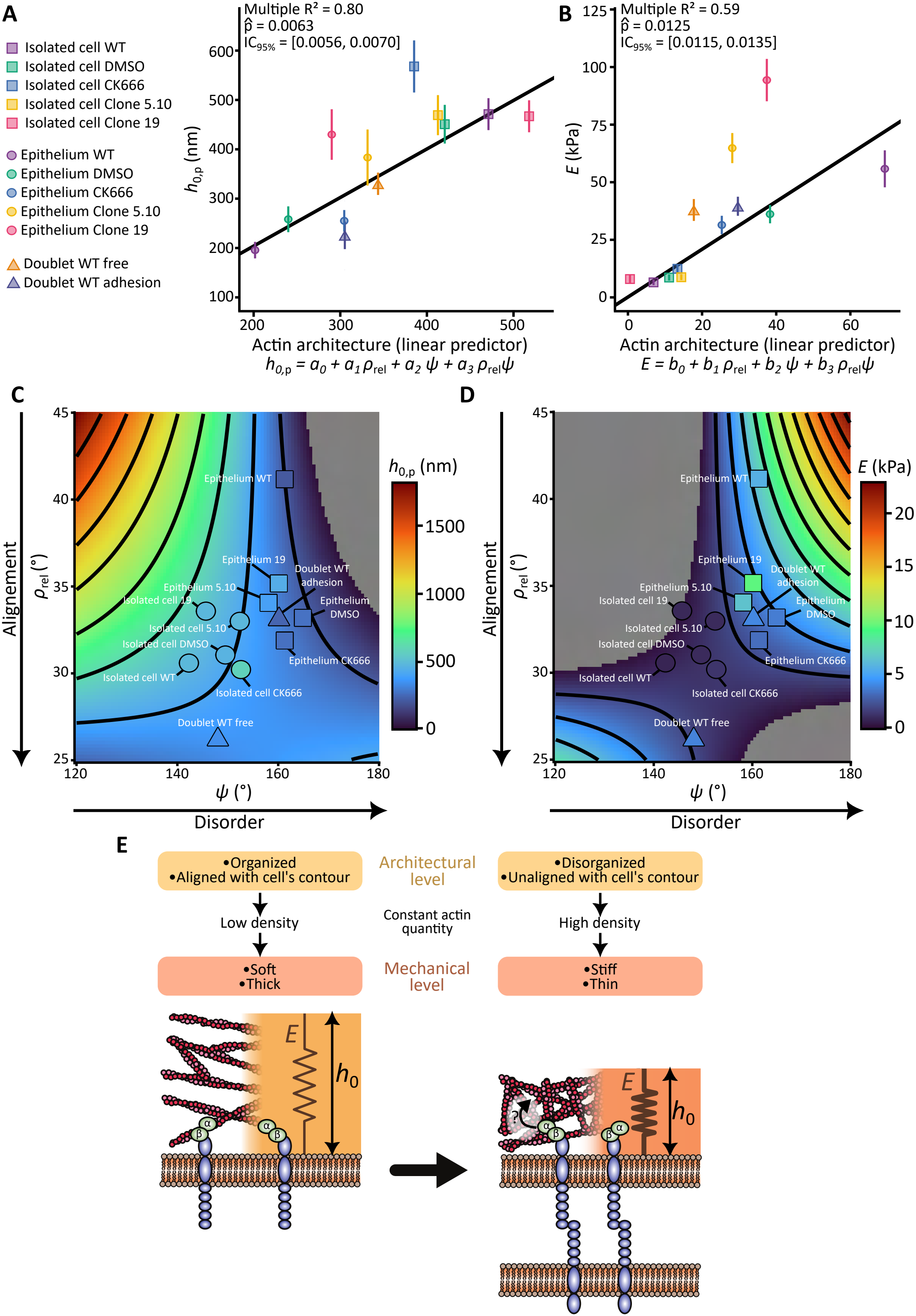
The molecular architecture of the cortex explains the mesoscopic mechanical properties of the cortex. **A.** Cortex thickness *h*_0,p_ measured by magnetic pincher as a function of the actin architecture measured by polarization-resolved microscopy on fixed cells with phalloidin-AF568 staining. **B**. Cortex elastic modulus *E* measured by magnetic pincher as a function of the actin architecture measured by polarization-resolved microscopy on fixed cells with phalloidin-AF568 staining. In A-B, points are averages per condition and the associated error bar is the SEM. The color indicates the condition. Averaged mechanical parameters (*h*_0,p_ and *E*) were fitted to actin organization (*ρ*_rel_ and *ψ* angles) using weighted linear regression (WLS). Black lines are the WLS fits. The actin architecture axis corresponds to the linear predictor of the WLS model. The goodness-of-fit of the models are given using multiple R^2^. The significance of the multiple R^2^ was evaluated using Monte-Carlo permutation test. The averaged p-values are reported 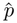 as well as the 95% confidence interval. **C**. Prediction of the WLS model and experimental values of *h*_0,p_ in a (*ψ, ρ*_rel_) space. **D**. Prediction of the WLS model and experimental values of *E* in a (*ψ, ρ*_rel_) space. In C-D, the heatmap color indicates values predicted by the model while the color inside disks indicates experimental values. Gray values indicate unphysical predictions (negative values). Dark lines are the isolines. **E**. Model of actin cortex re-organization at intercellular contacts. While cortex in isolated cell is mechanically soft and thick and architecturally sparse, organized with filaments well aligned along the cortex contour, at intercellular contacts the cortex is mechanically stiff but thin and architecturally dense, more disorganized and with filaments less aligned along the cortex contour. This mechanical-architectural transition relies on functional cadherin-catenin complexes.

Next, we used our WLS model to extrapolate *h*_0,p_ and *E* beyond the experimentally explored range (**Fig. 7C-D, S9A-B**). The model predicted that the thickest cortex is achieved with highly ordered filaments (low *ψ*) that are poorly aligned with the cortex contour (high *ρ*_rel_) (**Fig. 7C**). This result is consistent with the extreme picture of a cortex made of filaments that are all orthogonal to the cortex contour, as this arrangement maximizes the contribution of each filament length to the overall cortex thickness. The model also predicted that the stiffest cortex is achieved by highly disordered filaments (high *ψ*) unaligned with the cortex contour (high *ρ*_rel_) (**Fig. 7D**). This is consistent with disorder maximizing the number of contact points between filaments, which increases mechanical resistance in fiber networks^63,64^, in addition to the dominant effect of cortex densification. Furthermore, the model predicts that ordered filaments aligned along the cortex contour makes it stiffer too, which is consistent with a configuration that maximizes layers of contacts between filaments in the plane orthogonal to the pincher compression axis.

Finally, our results (**Fig. 1F, 3I-J, S3G-I**) support that the cortex behaves as a cellular solid^23^ in which the cortical F-actin quantity *Q* remains roughly constant around 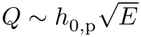 . Consistently, our model predicts physiologically accessible actin quantity, with variations less than a factor of 2 away from the mean even beyond the experimental range (**Fig. S9C**).

In conclusion, this statistical analysis (**Fig. 7**) demonstrates that the mechanical properties of the cortex are predominantly explained by its molecular architecture across our experimental conditions and that the model predicts physically plausible outcomes beyond this range.

## Discussion

Combining mechanical characterization at the cell scale with architectural characterization at the molecular scale provides an unprecedented mechanistic description of the actin cortex and its adaptation to intercellular adhesion (**Fig. 7**). In summary, we find that AJ-dependent intercellular adhesion triggers a thinning and stiffening of the actin cortex (**Fig. 1**,**2**). This is associated with a densification of the cortex at constant actin quantity and turnover (**Fig. 3**,**4**). This transition relies on the architectural reorganization of actin filaments that become less aligned along the cortex contour and more disorganized (**Fig. 5**,**6**).

Decades of observations of epithelial intercellular contact formation have shown a remodelling of cortical actin by intercellular adhesion^65,66^. Here, we quantify this remodeling by showing that the cortex thins by half upon adhesion, and that increased density occurs at nearly constant actin quantity (**Fig. 3**). This extends the previous observation of cortical actin conservation with variable cortex thickness and stiffness across a population of isolated cells^23^; suggesting a general principle of cortex homeostasis. Consistently, our model predicts that cortical actin quantity remains within bounds that do not exceed twice its mean regardless of its architecture in nearly all regions where stiffness and thickness are positive (**Fig. S9A**). In addition to the conservation of cortical actin quantity, we also show that its turnover rate is largely insensitive to intercellular adhesion (**Fig. 4**). These results challenge models in which cortex thickness is primarily determined by actin turnover while changes in the architecture are ignored^30,50,51^.

The quadratic scaling of elasticity with density is typical of cellular solids^49^, and we generalize this property of the cortex from isolated cells^23^ to the epithelium **(Fig. 1**,**3)**. A similar negative correlation between cortex elasticity and thickness has been observed in mouse oocyte^67^. Studies on *in vitro* reconstituted actin gels reveal a similar scaling in gels made of crosslinked or simply entangled filaments^21,68^, in contrast with the different scaling observed in Arp2/3-branched networks^69^. In line with this, our results show that cortex mechanics does not substantially rely on Arp2/3 activity^23^ (**Fig. S2D-G**). Additionally, *in vitro* reconstituted actin gels growing under mechanical resistance exhibit densification^21^. This suggests that cortex stiffening at intercellular contacts could in part result from the mechanical resistance of neighboring cells. However, the disruption of intercellular adhesion upon Ca^2+^ chelation demonstrates that a simple apposition of surfaces between neighboring cells is not sufficient to drive cortex stiffening (**Fig. 2A-D**). Moreover, the adaptation of the cortex thickness at intercellular contacts remains specifically dependent on α-E-catenin (**Fig. 2I-L**). This is consistent with the strong impairment of cadherin recruitment, AJ formation and maintenance, and with the decrease of adhesion energy upon α-E-catenin depletion^45,55,70^. Moreover, the maintenance of cortex homeostasis at α-E-catenin-deficient intercellular contacts is also disrupted, since thickness differs from that in WT cells whereas stiffness does not **(Fig. 2I-L)**. This suggests that α-E-catenin-dependent and -independent parallel mechanisms downstream of adhesion combine to ensure cortex thinning and actin conservation, such that density, and thereby stiffness, increase concomitantly. Interestingly, perturbation of the distance between the plasma membrane and the cortex in isolated cells also results in a change in cortex thickness with no effect on stiffness^25^, underscoring the importance of this interface, where α-E-catenin also exerts its connecting function, for the homeostasis of cortex mechanics. Furthermore, ROCK inhibition also resulted in cortex thinning with no change in stiffness at intercellular contacts (**Fig. S2H-K**) suggesting this effect might have less to do with actomyosin contractility at the cortex-cytoplasm interface than with other functions of ROCK at the membrane-cortex interface, such as the regulation of ERMs or cofilin^71,72^.

Changes in crosslinker content may also contribute to the transition in cortex mechanics upon adhesion. Indeed, synthetic optogenetic crosslinkers can tune cortical stiffness and thickness in isolated cells^73^. Similarly, in oocyte, the more isotropic, the stiffer and thinner the cortex is^67^. The transition to a network of filaments less ordered, and less aligned along the cortex contour upon adhesion (**Fig. 5 and S5C-E**) would be compatible with a shift in the balance between α-actinin, which crosslinks parallel filaments^74^, and filamin, which crosslinks intersecting filaments^75^. Both α-actinin and filamin have been implicated in intercellular adhesion previously^76,77^. Besides, a transcriptomic analysis of MDCK epithelia^78^ revealed that the most expressed crosslinkers are α-actinin 1 (*ACTN1*) and 4 (*ACTN4*), filamin A (*FLNA*) and B (*FLNB*), βII-spectrin (*SPTBN1*), and more modestly αII-spectrin (*SPTAN1*) (**Fig. S10A**). This analysis also showed that E-cadherin KO cells express significantly less filamin B, fimbrin (*PLS1*), βIII-spectrin (*SPTBN2*), βII-spectrin and αII-spectrin but more fascin 1 (*FSCN1*) (**Fig. S10B**). Yet, cells dKO for E-cadherin and cadherin-6 do not exhibit substantial changes in cortex mechanics, whether in the epithelium or not (**Fig. 2E-H**). This indicates that such differences in crosslinker content do not suffice to induce substantial changes in cortex mechanics, and would need to be stronger if they contribute to the transition upon adhesion. The high redundancy of actin crosslinkers^79^ may challenge the identification of the crosslinker combination responsible for the mechanical transition.

Of note, the effects at a distance of the adhesion surfaces in cortex mechanics, architecture and composition should not be ignored, nor should the crosstalk between cell-cell and cell-matrix adhesions. Adhesion to the substrate was previously shown to affect the mechanics of contact-free cell surfaces as well as intercellular adhesion^22,80^. Conversely, intercellular adhesion influences cell-matrix adhesion as well as the mechanics of contact-free cell surfaces^55,81,82^. Consistently, we observe similar effects at a distance in cell doublets (**Fig. 1I-K, 5E-F**).

Mechanical contrast between intercellular contacts and contact-free surfaces is essential for intercellular adhesion and tissue morphogenesis, and particularly through of interfacial tension, which depends on the cortex^9,10^. In isolated cells, interfacial tension depends on cortex thickness, although this relationship is not monotonic^24^. Simulations and *in vitro* works suggest that the architecture of the F-actin network is a key determinant of the ability of the cortex to transmit active contractility at the cell scale^24,83^. In line with this, the disordered (**Fig. 5D, F**), compact (**Fig. 3G-H**) and rigid (**Fig. 1E, K**) cortex that intercellular adhesion induces appears less adapted to this function. A dense and rigid network may constrain further contraction whereas its disorder may dilute tension across directions, resulting in a lower in-plane tension than that required at intercellular contacts. Moreover, greater steric hindrance within a denser cortex could restrict the penetration of NMII minifilaments into the cortex^84^. Nevertheless, the relation between cortex thickness, stiffness and interfacial tension at intercellular contacts remains to be directly determined in the same biological model. Such characterization has been made in oocyte and revealed an unexpected positive correlation between cortical tension and stiffness^67^.

Besides its mechanical consequences, cortex remodelling at intercellular contacts could have direct consequences on other biological functions, such as exocytosis. Cortical actin plays a dual role in exocytosis: it acts as a physical barrier in early steps and later provides force to support vesicle fusion^85^. Presumably, the capacity of the cortex to hinder exocytic vesicles could depend on both its thickness and its density. Hence, the remodelling of the cortex could regulate protein targeting through exocytosis regulation and thereby contribute to the apicobasal polarity. In addition, the actin cortex regulates plasma membrane topology^59^, and its remodelling could directly affect the ability to build structures such as intercellular digitations that are important for the stability of intercellular contacts^86,48^.

Finally, the observation that cancer cells are softer than their healthy counterparts^87^ could be linked to their impaired ability to form intercellular adhesions and, therefore, to signs of reversion toward an isolated lifestyle^4^.

## Materials and methods

### Cell culture

Madin-Darby Canine Kidney (MDCK) type II cells were cultured in DMEM low glucose media (Gibco, catalog # 31885-023) supplemented with 10% Fetal Bovine Serum (Gibco, catalog # A5256701) and 100 U/ml penicillin-streptomycin (Gibco, catalog # 15140-122). Cells were maintained at 37 °C with 5% CO_2_ in a humidified incubator. Cells were routinely tested for mycoplasma contamination throughout the study.

### CRISPR-Cas9 cell line

α-E-cat/*CTNNA1* knockout MDCK cells were generated using CRISPR-Cas9 system. Guide RNA (gRNA) were designed with CHOPCHOP online tools^88^, targeting canine *CTNNA1* sequences in exons 2 and 5. Sequences of oligonucleotides were as follows: 5’-GAAAATGACTTCTGTCCACACAGG -3’ (gRNA.5, exon 2, covering the MTSVHTG protein sequence); 5’-AGTCTAGAGATCCGAACTCTGG -3’ (gRNA.2, exon 2, covering the SLEIRTLA sequence) and 5’-ATATATAAGCAGCTGCAGCAACGG-3’ (gRNA.3, exon 5, covering the IYKQLQQAV protein sequence). Single guide RNA (sgRNA), Cas9 nuclease (HiFi) and duplex buffer were purchased from Integrated DNA Technologies. RNAs were reconstituted and diluted to 5 μM with duplex buffer; Cas9 protein to 10 μM with PBS. MDCK cells were plated in 12-well plates at a seeding density of 1.0 x 10^5^ cells in 1 mL DMEM-complete a day before. For one reaction, sgRNA (20 μL), Cas9 (15 μL), DMEM (30 μL, no serum and antibiotics) and Lipofectamine RNAiMax (4 μL, Invitrogen) were mixed and incubated at room temperature for 20 min. The complex was treated to the cells in complete medium and incubated overnight at 37 ^o^C and 5% CO_2_. The medium was changed and the cells were allowed to recover for one day. Cells were split to maintain 30-50% confluency. The sgRNA-Cas9 treatment was repeated 3 times. Cells were expanded and sorted with a flow cytometer (FACS Melody, BD) to 96-well plates to grow single cell colonies. The colonies were screened for low/null α-E-cat expression by western blot using an α-E-cat C-terminal antibody (BD Biosciences #610194, mAb clone 5 raised against amino acids 729-906). Knockout cell lines 5.10 and 5.4 (via gRNA.5) and 2.2 (via gRNA.2) retain a large portion of the α-cat sequence (to varying degrees), likely due to alternative translation initiation at the MVRAA sequence (exon 4), as seen previously^89^. To completely delete α-E-cat, we used a dual-guide strategy (gRNA5 + gRNA.3), resulting in clones 32, 19 and 5, which completely lack the α-E-cat C-terminal epitope.

The MDCK cell line dKO for E-cadherin (CDH1) and cadherin-6 (CDH6) was generated by CRISPR-Cas9 previously^41^ (gift from the Ladoux-Mège laboratory).

### Transfection

Cells were transfected with the following constructs: GFP-UtrCH (gift from William Bement, AddGene Plasmid #26737)^53^, Af7, L22 and L45^58^. 70% confluent MDCK grown overnight in a 12-well plate were transfected with 1μg DNA using the TurboFect Kit (ThermoFisher R0532). After 24h, cells were cultivated under geneticin selection (sulfate G418, ThermoFisher 10131035) at the concentration of 500μg/ml for 4 days. Then, cells were FACS sorted based on fluorescent signal.

### Stable cell line establishment

The Af7, L22 and L45 MDCK stable cell lines were established by transient transfection followed by antibiotic selection and FACS selection. Briefly, 70% confluent MDCK cells grown overnight in a 12-well plate were transfected with 1μg of Af7, L22 or L45 geneticin resistant plasmids using TurboFect Kit (ThermoFisher R0532). Non-clonal populations were used for experiments.

The MDCK stable cell line expressing Lifeact-GFP is a gift from the Ladoux-Mège laboratory^41^.

### Drugs and treatments

Cells were treated with the following drugs, concentrations and incubation times: Y-27632 at 10μM for 30min-1h (Merck Y0503), CK-666 at 200μM for 1h (fixed sample) or at 100μM for 30min-1h (live sample) (Sigma-Aldirch SML0006), EGTA at 10 mM for 1-2h. Control conditions were treated with an equivalent volume of either DMSO (for Y-27632 and CK-666) or water (for EGTA).

### Micropatterning

We followed the photolithography micropatterning protocol from Azioune et al.^90^. Briefly, coverslips (1.5H ThorLabs, Catalog # CG15XH1) were oxidized in a plasma-cleaner (Harrick Plasma) during 5 min. Coverslips were PEG-coated by incubating them on a drop of PLL-g-PEG [Surface Solutions, PLL(20)-g[3.5]-PEG(2)] (0.1 mg/mL diluted in water, 10 mM HEPES, pH = 7.4) in a moiety chamber during 1h. After coating, patterns were printed using a deep UV lamp (Jelight Company Inc, catalog # 342-220) with radiation passing through a photomask (DeltaMask) during 5 min. Finally, patterns were fibronectin-coated by incubating coverslips with a solution of fibronectin (Merck, catalog # F1141) (50 μg/mL diluted in water) during 1 h. Coverslips were stored at 4 °C in PBS. Micropatterns used in this study were 20 µm diameter disks.

### Magnetic pincher

#### Isolated cells and doublets sample preparation

MDCK cells were incubated overnight in a T25 flask with ~6.10^6^ M-450 Dynabeads (ThermoFisher Dynabeads™ M-450 Epoxy, 14011) coated with fibronectin (Merck, Fibronectine bovine plasma, F1141). MDCK with internalized beads were trypsinized (Gibco, catalog # 25300054) for 10-15 min and then diluted in a DMEM medium with 10% Fetal Bovine Serum and 100 U/ml penicillin-streptomycin. To enrich the proportion of cells with internalized beads, suspended cells were transferred in a Falcon tube held vertically above a magnet. After 20s, the lower fraction of suspended cells was collected. About 2.10^5^ cells from this enriched fraction were added either on coverslips with 20 μm-diameter disk micropatterns (isolated micropatterned cell condition) or on glass coverslips (isolated unconstrained cell and doublet condition). Isolated cells on micropatterns were attached after a 20 min incubation at 37°C. Unattached cells were washed using DMEM-Fluorobrite (Gibco, catalog # A1896701) supplemented with 20 mM HEPES (Gibco, catalog # 15630-056) and 100 U/ml penicillin-streptomycin, without drying the substrate. In all these conditions, cells were incubated at least 4h with DMEM-Fluorobrite to let them spread. Before imaging, 1.10^6^ of extracellular M-450 Dynabeads coated with fetal bovine serum were added to the dish. In the doublet condition, the plasma membrane dye CellMask Orange was diluted 1:10.000 (InVitrogen C10045) before imaging to highlight cell contours.

#### Epithelium sample preparation

A suspension of trypsinized MDCK was incubated overnight on glass coverslips in a DMEM medium with 10% Fetal Bovine Serum, 100 U/ml penicillin-streptomycin and ~2.10^6^ M-450 Dynabeads coated with fibronectin. MDCK cells spread, internalized beads and built a confluent epithelium overnight. Before imaging, uninternalized beads were washed with PBS, and culture medium was replaced by DMEM-Fluorobrite supplemented with 20 mM HEPES and 100 U/ml penicillin-streptomycin. The plasma membrane dye CellMask Orange was diluted 10.000x before imaging to highlight cell coutours.

#### Imaging

Magnetic pincher experiments were conducted on the (affectionately named) “pistol shrimp” set-up: an Axio A1 inverted microscope (Carl Zeiss, Germany) with an oil immersion 100x/1.4 NA objective equipped with an Orca Flash4 camera (Hammamatsu, Japan) with a 16-bits dynamic range. The z-position was controlled with a PIFOC focus scanner (PIFOC P-721.CDQ, Physik Instrumente, Germany). The microscope was equipped with environmental control for a temperature of 37°C.

The magnetic field was generated with a pair of coaxial coils (custom made by SBEA Technologies, France) and of permanent magnets positioned symmetrically relatively to the sample. The magnitude of the field was controlled through the electric current in the coils, connected in series and powered by a bipolar operational power supply amplifier 6A/36V (Kepco, USA). A home-made LabVIEW software combined with a DAQ (Data Acquisition Module, #NI6343, National Instruments, USA) controlled both the camera and the z-position, and synchronously read the electrical current intensity in the coils.

Bead localization was performed using bright-field. To track bead centers, we relied on the light spot 4 µm below their equatorial plane. This bright spot corresponds to an optical pattern that appears below the bead under incident light. The center of mass of the spot gives nanometric precision in the xy plane^30^. The z position is determined by comparing the observed intensity profile with a reference depthograph (see next section). This procedure results in a typical error between 8 and 24 nm on the 3D distance between a pair of beads^23,30^. The pinching consisted of 6 repetitions of the same steps:

1. A step where the magnetic field was constant with a magnitude *B*_0_. Beads were imaged using z stacks every 600ms for 5s.
2. A step where the magnetic field decreased from *B*_0_ to *B*_0_ − 28.5mT according to a sigmoid function. Beads were imaged at a single z every 100ms for 2s.
3. A step where the magnetic field was constant with a magnitude *B*_0_ − 28.5mT. Beads were imaged at a single z every 100ms for 2s.
4. A step where the magnetic field increased from *B*_0_ − 28.5mT to *B*_0_ + 38mT following a function ∝ *t*^4^ (with *t* the time). Beads were imaged at a single z every 15ms for 1.5s.
5. A step where the magnetic field decreased from *B*_0_ + 38mT to *B*_0_ following a function ∝ *t*^4^. Beads were imaged at a single z every 100ms for 1.5s.

The magnitude *B*_0_ corresponded to the field generated by permanent magnet (~32mT). Fluorescence images (CellMask staining) were acquired before the pinching procedure.

#### Depthograph

To obtain the z position from the 3 images z-stack of the bright spot, we compared the observed diffraction patterns at different z with a reference profile named depthograph. This depthograph was generated from z-stacks (20 nm step with a range of 8 µm) of more than 10 immobile beads. For each bead, the center of mass of the bright spot was tracked for each z to build a centered xz-profile. Then these profiles were aligned along the z-axis using the point of maximal intensity as a reference, and averaged to obtain a depthograph. A depthograph was generated for each independent experiment to account for small optical changes.

#### Bead radius

Bead radius *r* was measured for each new batch of beads. Briefly, beads self-organized into long chains under a constant external magnetic field. We imaged the bright spots of these chains as previously explained. Using the bead center detection routine detailed below, we determined the distance between all pairs of neighbors in the chains. The average was taken as a reference value for 2*r* justified by the fact that the population is monodisperse (typically <50 nm), as verified experimentally.

#### Analysis

The method is explained in full in Vermeil et al.^23^ and briefly presented below. After tracking beads over the time-lapse as explained above, the attraction force between the beads was computed according to:

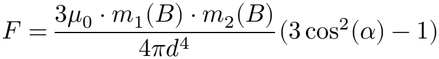

with *µ*_0_ the vacuum magnetic permeability, *d* the 3D distance between the beads, *α* the angle between the direction of the magnetic field and the center-to-center direction, *m*_1_(*B*) and *m*_2_(*B*) the magnetic moments of the beads given by:

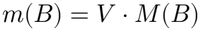

with *V* the volume of the bead (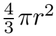 with *r* the bead radius), and *M*(*B*) the magnetization of the bead measured experimentally^23^. The magnetic field *B* was the sum of the external magnetic field generated by the coils and the permanent magnets, with the induced magnetic field from the first neighbor beads given by:

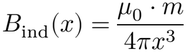

If chains of beads were involved instead of pairs, we modeled the chain as a series of aligned point magnetic moments spaced apart by a distance 2*r*, taken into account in the calculation of forces from first neighbors^23^.

Finally, the force-indentation curve was fitted with a mechanical model from Chadwick^33,91^, which considers the cortex as an isotropic and linearly elastic thin layer indented symmetrically by two large spheres with no contact adhesion:

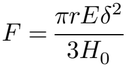

with *E* the cortex elastic modulus and *δ* = *H* − *H*_0_ the indentation, with *H* the total cortex thickness and *H*_0_ the total unloaded cortex thickness. The total cortex thickness was given by *H* = *d* − 2*r* with *d* the center-to-center 3D distance between the beads pair. The unloaded thickness of the cortex *h*_0,p_ at contact-free surfaces was simply *h*_0,p_ = *H*_0_, and the average thickness was *h*_0,p_ = *H*_0_/2, assuming equal contribution of both cortices. Even if both cortices contributed unequally, it would not bias the sample averages of *h*_0,p_.

The fit was restricted to points with a force <400pN to mitigate stress stiffening effects observed during compression, and for *B* > 2.5mT to remove noisy data. Each compression was fitted individually and only fits with a pseudo-R^2^ greater than 0.8 were considered. Pseudo-R^2^ is defined as 1 − *SSE*/*SST* with *SSE* the Sum of Squared Errors (i.e. the sum of squared residuals) and *SST* the Sum of Squared Total (i.e. the sum of squared deviation of the predicted values to the mean). The reported *E* and *h*_0,p_ were averaged over the 6 compressions for a given cell. Fitting was done in R (version 4.4.3) using the package minpack.lm.

The temporal fluctuations of cortex thickness (**Fig. S1D**) were measured as the difference between the 90th and 10th percentiles of the cortex thickness^30^ measured between compression-relaxation cycles with a magnetic field *B*_0_, over a total time course of 2 min. These fluctuations were correlated with the median evaluated over the same time window.

### Actin staining on fixed samples

Cells seeded on 25 mm diameter coverslips (1.5H ThorLabs, Catalog # CG15XH1) were fixed with pre-warmed PBS + 4% PFA (ThermoFisher J61899.AK) on a 37°C warming plate (Merck BAF370151000-1EA) for 15 min. Coverslips were washed with PBS and permeabilized with a PBS + 0.1% Triton X-100 solution for 10min. Coverslips were washed with PBS and incubated in a moist chamber with 20 μl drop of PBS + 2% BSA (Merck A7906) containing Phalloidin Alexa Fluor 488 (ThermoFisher A12379) or Phalloidin AlexaFluor 568 (ThermoFisher A12380) diluted 1:400 for 1h. Coverslips were finally washed in PBS and then in water before being mounted with FluoroMount (Sigma-Aldrich F4680).

### Microscopy

#### Sample preparation

To prepare epithelium samples, a high concentration suspension of trypsinized MDCK cells was incubated overnight on glass coverslips in a DMEM medium with 10% Fetal Bovine Serum and 100 U/ml penicillin-streptomycin. MDCK cells spread and built a confluent epithelium overnight. To prepare an isolated cell/doublet sample, a low concentration of suspension of trypsinized MDCK was seeded on a glass coverslip in DMEM medium with 10% Fetal Bovine Serum and 100 U/ml penicillin-streptomycin, only 4-6h before imaging. This timing ensures cells to have time to adhere and spread but not divide. The sample spontaneously exhibited both isolated cells and doublets.

Live cells were imaged in fluorodishes (World Precision Instrument, FD35-100) and medium was switched to DMEM-Fluorobrite supplemented with 100 U/ml penicillin-streptomycin before imaging, and with 20 mM HEPES if the microscope was not equipped with CO_2_ control.

#### Phase contrast microscopy

Cells were imaged on a widefield Axio Observer Z.1 microscope (Zeiss) using phase-contrast illumination, with a 10x/0.45 Plan-Apochromatic dry Ph1 objective and a sCMOS Orca Flash 4 LT plus camera (Hamamatsu). The microscope was equipped with environmental control (5% CO_2_, 37°C).

#### FRAP

Live samples were imaged on a Yokogawa Spinning Disk CSU-X1 microscope with a Plan-Apochromat 100x/1.4NA Oil immersion objective. The microscope was equipped with environmental control (5% CO_2_, 37°C). Fluorescence was acquired by 488 nm laser excitation with a 525/50 emission filter and onto an sCMOS PRIME 95B camera (Teledyne-Photometrics). Photobleaching was achieved using the 488 nm FRAP laser controlled by the GATACA system. Images were acquired with a time interval of 150 ms, 22 pre-FRAP frames and 197 post-FRAP frames. FRAP ROIs were disks with a typical radius of 1μm centered on the actin cortex.

Fluorescence intensity was corrected for spontaneous photobleaching, background subtracted and normalized to 1 on the last frame before the induced photobleaching. The fluorescence recovery *I*(*t*) was fitted with:

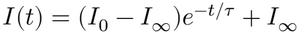

with *I*_0_ the fluorescence intensity just after photobleaching at *t* = 0, *I*_∞_ the fluorescence intensity when *t* → ∞. The immobile fraction was given by (1 − *I*_∞_)/(1 − *I*_0_). Assuming the fluorescent probes do not unbind F-actin until the filaments depolymerize and do not affect the filament stability, the characteristic recovery time *τ* is a measure of actin turnover^52,92^.

Recovery curves were fitted individually and only fits with a pseudo-R^2^ above 0.6 were considered. Recovery curve analysis was done in R (version 4.4.3) using the package minpack.lm.

#### Confocal microscopy and AiryScan

Cells were imaged on a Confocal LSM980 with 63x/1.4 Plan-Apochromat Oil objective using the AiryScan2 SuperResolution module. The microscope was equipped with environmental control (5% CO_2_, 37°C). Samples were excited with the 488 nm laser line with a pinhole set at 1 Airy Unit and a MBS 488/639 dichroic. Images were deconvolved using the Zen Blue 3D processing module.

The PSF was experimentally measured with a z-stack (following Nyquist criterion for the Δz) of 175 nm-diameter calibration beads (PS-Speck, ThermoFisher P7220). The PSF was determined by i) fitting a 2D gaussian curve in the equatorial plane (plane of maximum gradient) of the beads and ii) using the MetroloJ QC ImageJ/FiJi plugin. Both methods gave PSF estimates that differed less than 5%. The green (505/515 nm) beads excited with the 488 nm laser line gave a PSF with a FWHM of 159.89 nm with a 95% confidence interval of [156.46 nm, 161.32 nm].

#### Polarization-resolved microscopy

Cells were supplemented with 20 mM HEPES and kept at 37°C in a heating chamber (OkoLab, Cat#H301-TUNIT-BL). Fluorescence images were acquired with a confocal spinning disk unit (CSU-X1-M1, Yokogawa) connected to the side-port of an inverted microscope (Eclipse Ti2-E, Nikon) using a x2 magnifier (Yokogawa), a Nikon Plan-Apochromat 100x/1.45 NA oil immersion objective lens and an iXon Ultra 888 EMCCD camera (Andor). The laser excitation was provided by polarized continuous lasers (488- and 561-nm laser lines, Sapphire, Coherent) combined with a set of dichroic mirrors, each of the laser being used separately with a typical power of 0.5 mW at the entrance of the spinning disk. The spinning disk was equipped with an emission filter wheel with filters adapted to the emission: band pass 540/80 for Af7 (FF01-540/80, Semrock) and band pass 593/46 for AlexaFluor 568 (FF01-593/46, Semrock). Z-stacks were acquired with a Δz interval of 0.5μm using a piezo stage (P-736, PI).

The modulation of excitation polarization is described elsewhere^93,94^. Briefly, laser beams were sent into an electro-optic modulator (EOM) (Pockels cell, No 28-NP; Quantum Technology) followed by a quarter wave plate (WPQ05M-488; Thorlabs) to generate a linear rotating polarization (calibrated as previously described^93^). Polarization distortions of the spinning disk dichroic mirror were compensated experimentally and remaining distortions were characterized as previously described^93^. The beam was then expanded using a 10× telescope (BE10, Thorlabs) and sent directly to the microlens array of the CSU by reflection on a second entrance mirror. The microlens and pinhole arrays of the CSU disks rotated synchronously at a speed of 1,800 rpm, while the EMCCD and EOM were synchronized to ensure fast stack recording of a pre-defined number of incident polarizations^93^. Exposure times were in the range of 0.1-1s per polarization angle, and 18 polarization angles were measured per stack, which amounted to a few seconds of exposure per stack.

Polarimetry stacks were first processed with the open-source image processing software ImageJ/Fiji. Images within each polarimetry stack were drift-corrected using the StackReg plugin. Analysis of the measured angles per pixel was done with the open-source software PyPOLAR (https://github.com/cchandre/Polarimetry). The analysis was described previously^59^. The measured *ρ* and *ψ* were the ensemble average of the dipoles orientation and the angular aperture explored by all dipoles, respectively, projected in the horizontal plane of the focal volume. They were deduced from the measurement of the intensity modulation *I*(*α*) in the pixel ^59^:

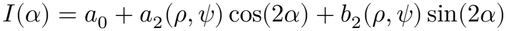

with *α* the orientation of the incident linearly polarized electric field. To retrieve *ρ* and *ψ* from *a*_2_(*ρ, ψ*) and *b*_2_(*ρ, ψ*), the intensity *I*(*α*) was modeled by:

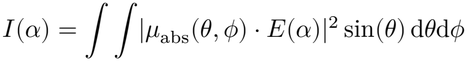

with *μ*_abs_ the absorption dipole vector with an orientation *θ, ϕ*, and *E*(*α*) the incident linearly polarized electric field. This model allowed the construction of a map of the dependence of *a*_2_(*ρ, ψ*) and *b*_2_(*ρ, ψ*) as functions of (*ρ, ψ*). Without any distortions, these maps take the form of disks from which (*ρ, ψ*) can be unambiguously determined^59^.

### Image analysis

#### Circularity

From the cross-section area *A* and perimeter *P* of the cell:

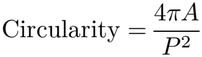

Perimeter and cross-section area were measured from cell segmentation. Isolated cells were segmented manually with an intensity threshold on fluorescent images, or with a ROI manually drawn on bright-field images. In magnetic pincher experiments, the two relevant cells in the epithelium were manually segmented. In AiryScan and polarimetry experiments, cell segmentation was achieved automatically using Cellpose-SAM^95^.

#### Density

Cell density per field of view (FOV) was determined by manually counting cells within each FOV, excluding cells intersecting two predefined FOV borders to minimize border effect.

#### Cortex contour and segmentation

We defined the cortex contour as the closed curve along the cortex within the focal plane. Segmentation of the cortex was obtained be expanding the width of the cortex contour of approximately 200 nm. To obtain the cortex contour, an approximate contour was first determined and then optimized through an iterative process. The first step depended on the biological condition:

a. Isolated cells were manually segmented based on an intensity threshold. The boundary of the cell mask was the unoptimized cortex contour.
b. For doublets and cell-cell contacts in α-E-catenin mutant cells, the unoptimized cortex contour was manually drawn.
c. Cells in epithelium were automatically segmented with Cellpose-SAM^95^. The boundary of each cell mask was the unoptimized cortex contour.

The optimization step worked as follow: a square of length *L* was drawn around each point of the cortex contour spaced by a distance *L*. In each square, the center of mass of the actin staining was determined. These new points were then fitted with a spline and defined the new cortex contour. The process was repeated with a smaller *L*. 6 steps of optimization were typically done with an initial *L* of about 300 nm decreased of 20 nm each step.

#### Optical actin cortex thickness

The cortex contour was determined as above from actin staining imaged by AiryScan (see *Confocal microscopy and AiryScan* section). Intensity profiles perpendicular to the cortex contour were generated along the cell perimeter. A cortex thickness and an actin density were determined for each intensity profile. In the intensity profile *I*(*x*) with *x* the position along the profile, the cortex signal was sandwiched between two cytosolic signals (in the epithelium) or between a cytosolic signal and a background signal (in isolated cells). To discriminate automatically these 3 regions along the profile, a smoothed version *I*_smooth_(*x*) of *I*(*x*) was computed using LOESS regression (Locally Estimated Scatterplot Smoothing). The *I*_smooth_(*x*) was then numerically differentiated. The total variance of d*I*_smooth_/d*x* was decomposed into the sum of intra-region and inter-region variances. The boundaries *x*_1_ and *x*_2_ between the 3 regions were chosen to minimize the intra-region variance and maximize the inter-region variance.

With *B*_1_ as the average intensity in the region *x* < *x*_1_, *B*_2_ the average intensity in the region *x* > *x*_2_, *x*_max_ the position of *I*_max_, the maximum value of *I*(*x*) in the cortex region (*x*_1_ < *x* < *x*_2_) and finally *L*_1_ the distance between *x*_max_ and the position of *I*(*x*) = (*I*_max_ − *B*_1_)/2 in the region *x*_1_ < *x* < *x*_max_, and *L*_2_ the distance between *x*_max_ and the position of *I*(*x*) = (*I*_max_ − *B*_2_)/2 in the region *x*_max_ < *x* < *x*_2_, we defined the FWHM as the sum of *L*_1_ and *L*_2_, such that the asymmetry between *B*_1_ and *B*_2_ did not bias the FWHM.

With *h*_0,f_ the cortex thickness estimated by fluorescence microscopy (in contrast to the thickness estimated by the magnetic pincher *h*_0,p_), the thickness of the cortex at contact-free surfaces was simply *h*_0,f_ = FWHM, and the average thickness of single cortex at intercellular contacts was *h*_0,f_ = FWHM/2, assuming equal contribution of both cortices. Even if both cortices contributed unequally, it would not bias the sample averages of *h*_0,f_ .The apparent actin quantity 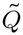 (proportional to the true actin quantity *Q*) was defined as the area under the curve in the cortex region with a mean background subtraction:

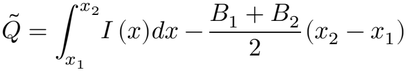

The apparent actin density 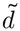 was simply defined as 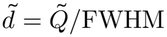.

Median values of *h*_0,f_ and 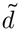 over the cell perimeter were used as cell-level measurements.

#### Polarimetry

The mean orientation *ρ* and disorder *ψ* were computed on every pixel of the polarimetry images stacks using PyPOLAR (see the *Polarization-resolved microscopy* section). A mask was subsequently applied to filter values outside the structure of interest (cortex or stress fibers). Cortex segmentation was performed as indicated in the *Cortex contour and segmentation* section. Stress fiber segmentation was simply achieved by manually tracing a short straight line along the length of the stress fiber then widened to ~200 nm.

The resulting mask was then applied and saturated pixels were removed from the analysis. For each pixel, the mean orientation relative to the reference *ρ*_rel_ was defined as the angle between the mean orientation of the actin network *ρ* and the tangent to the cortex contour or the stress fiber axis at that position.

### Statistical methods

#### Global framework

The number of cells and the number of independent repetitions is indicated in the legend. Because cells in an epithelium were not necessarily independent, measurements were averaged per FOV to avoid pseudo-replication. Isolated cells and doublets were assumed to be independent, directly setting the sample size.

Data were plotted as scatterplots or boxplots. In boxplots, the middle bar indicates the median, the lower and upper hinges are the 25^th^ and 75^th^ percentiles, respectively, and the whiskers are the minimum and maximum excluding outliers, defined as points more extreme than 1.5*IQR (Inter-Quartile Range) from hinges. Individual measures are sur-imposed on the boxplots with colors indicating independent repetitions.

Measurements are reported in the text in the form of average ± standard error of the mean. Model parameters are also reported with their standard error.

The statistical tests are indicated in the legend. Tests are always two-sided, and a multiple comparison correction is applied when needed. We relied on parametric tests when the sample size was sufficiently high (*n* ≥ 30), taking advantage of the asymptotic properties of the tests. For the comparison of two conditions, we used the Mann-Whitney-Wilcoxon test (*n* < 30) or the Welch t-test (*n* ≥ 30 in each sample). When data were paired, we used paired Wilcoxon (*n* < 30) and t-tests (*n* ≥ 30 in each sample). When more than two conditions were compared, we relied on Kruskal-Wallis and Dunn *post hoc* tests with Bonferroni-Holm correction (from the R package dunn.test) (*n* < 30), or Welch ANOVA and a Games-Howell *post hoc* test (using the R rstatix package) (*n* ≥ 30 in each sample). When the number of pairwise comparisons was high, we reported p-values under the Compact Letter Display format to enhance clarity^96^: conditions sharing a common letter are not significantly different at the 5% level of significance. Otherwise, significance is indicated with the following convention: ns p>0.05, * p<0.05, ** p<0.01 and *** p<0.001.

Finally, correlation was measured by Pearson correlation coefficient and determination coefficient R^2^, and tested with a t-test thanks to the asymptotic properties of the test. When precision on the value of the slope was important, we used Standardized Major Axis (SMA) regression, which corrects for regression dilution assuming that error variance on each axis is proportional to the variance of the corresponding variable^97,98^. When SMA regression was used, the reported R^2^ and the significance still relied on the classical Pearson correlation coefficient significance test. Specific analyses are described in the next sub-sections. All statistical analyses were made with R [R Core Team (2021)].

#### Multiple Linear Regression

We used Multiple Linear Regression to compare the mean relative orientation *ρ*_rel_ and disorder *ψ* between isolated cell and epithelium conditions while accounting for potential effects of cellular circularity *c*. The basic form of the model was:

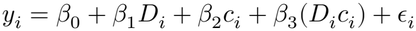

with *i* the statistical unit on which measure is made, *y* either *ρ*_*rel*_ or *ψ, D* a dummy variable (0 for isolated cells, 1 for the epithelium), and *ϵ* the error. This basic form was extended with an additional dummy variable to assess the effects of Arp2/3 inhibition (0 for DMSO, 1 for CK666). Interaction terms were introduced sequentially by order: all first-order interactions were added simultaneously, followed by all second-order interactions, and so forth. At each step, the improvement in model fit was assessed using an F-test, and the corresponding block of interaction terms was retained only if the improvement was statistically significant.

To improve the interpretability of the regression coefficients, circularity was mean-centered prior to fitting the model. In this parameterization, the Condition coefficient represents the estimated difference between conditions at the average level of Circularity, while the interaction term tests whether the relationship between *c* and *y* differs between conditions.

Diagnosis of the model was performed using the R package performance^99^. This analysis revealed heteroskedasticities and minor multicollinearities (Variance Inflation Factor < 10). To be robust against heteroskedasticity, parameters’ estimates significance was determined using sandwich estimator^100,101^ with the R package sandwich and the HC3 method^102^.

#### Weighted Linear Regression (WLS)

The regression of cortex thickness *h*_0,p_ and elastic modulus *E* over mean relative orientation *ρ*_rel_ and disorder *ψ* was performed at the condition-level since both types of measurements were not simultaneous, and an interaction term was included:

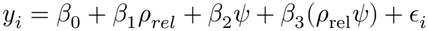

with *i* the condition, *y* either *h*_0,p_ or *E*, and *ϵ* the error. The heteroscedasticity of the data was accounted for using the inverse of the Standard Error of the Mean (SEM) per condition as weight in Weighted Linear Regression (WLR). A Leave-one-condition-out analysis performed on the determination coefficient R^2^ demonstrated that the analysis was not biased by a single outlier despite the low sample size.

Because the sample size was low, we did not measure the significance of each parameter but relied on the global phenomenological agreement of the model with data. To ensure a robust estimate of goodness-of-fit significance we performed a Monte-Carlo permutation test. 50.000 random permutations (using the R package combinate) were made, and the R^2^ statistic was used to estimate the p-values. A 95% exact binomial confidence interval of the p-values was computed (using the R package Hmisc).

### RNAseq

RNAseq data came from the GEO public database (GSE234079) comparing MDCK WT with MDCK KO for the E-cadherin (*CDH1*), both under 70-80% confluent monolayer expression^78^. Each condition contained 3 replicates. The original library was processed using the Stranded mRNA Prep kit (Illumina) and sequenced on an Illumina Nextseq 500 instrument using 75 base-lengths read V2 chemistry in a paired-end mode.

Data was re-analyzed from Sequence Read Archive (SRA) files. FASTQ files were extracted using the SRA toolkit (https://github.com/ncbi/sra-tools) and control quality was performed with FastQC. Reads were aligned on *Canis lupus familiaris* reference genome (GCF_011100685.1) and counted using the Rsubread R package version 2.22.1^103^. Transcripts Per Million (TPM) were used as a relative expression measure to compare expression between transcripts. TPM for transcript *i* was estimated as:

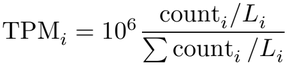

with count_*i*_ the read count associated to transcript *i* and *L*_*i*_ the transcript length. Differential expression analysis was performed using the DESeq2 package version 1.48.2^104^.

## Data and Code Availability

The code used to analyze polarization-resolved microscopy data was released as PyPOLAR, a Python-based application: https://github.com/cchandre/Polarimetry

The core code used to analyze magnetic pincher experiments is publicly available: https://github.com/jvermeil-biophys/CortExplore

The rest of the code and data are available upon reasonable request.

## Acknowledgments

We acknowledge Simon de Beco and René-Marc Mège for sharing and gifting antibodies, cell lines and drugs during this project. We are grateful to Djibril Montaville and Matthieu Piel for fruitful discussions.

We acknowledge the ImagoSeine core facility of the Institut Jacques Monod, member of the France BioImaging infrastructure (https://ror.org/01y7vt929) supported by the French National Research Agency (ANR-24-INBS-0005 FBI BIOGEN) and GIS-IBiSA.

## Author contribution

H.L: Conceptualization, methodology, investigation, formal analysis and writing, funding acquisition.

J.V: Methodology, Software. A.J: Methodology.

P.P.G: Resources. C.P.G: Resources.

M.M: Methodology, Resources, Critical intellectual inputs.

S.B: Methodology, Resources, Critical intellectual inputs.

O.d.R: Conceptualization, methodology, resources, critical intellectual inputs, writing, funding acquisition.

J.H: Conceptualization, methodology, resources, critical intellectual inputs, writing, funding acquisition.

N.B: Conceptualization, supervision, writing, funding acquisition.

## Fundings

This work was funded by the Agence Nationale pour la Recherche (ANR-21-CE13-0048) and by the Fondation ARC pour la recherche sur le cancer (ARCPOST-DOC2023010005924 to HL).

## Conflict of interest

The authors declare no competing interests.

## Notes

### Competing Interest Statement

The authors have declared no competing interest.

