## Supplementary material for "Intercellular adhesion triggers a mechanical transition in the actin cortex"

### Cell-cell junction triggers a mechanical transition in the actin cortex

* : Corresponding authors: hugo.lachuer@ijm.fr & nicolas.borghi@ijm.fr


This PDF file includes:

Supporting text SM1 to SM2

Supporting figures S1 to S10

Tables S1 to S7

Captions of the supplementary movies

Supplementary references

### **Supporting text SM1**: Optical thickness of the actin cortex.

This supporting text gives the formal derivation that the Full-Width Half-Maximum (FWHM) is an asymptotically unbiased estimate of the cortex thickness. The derivation relies on the fact that the positions at which the half-maximum intensities are measured are asymptotically unbiased. This latter property relies on the symmetry of the Point Spread Function (PSF). Given a density profile of fluorophores, the measured signal is the convolution of the fluorophore density with the PSF. In the high cortex thickness limit, the half-maximum is reached when half of the symmetrical PSF is under the density profile, which precisely happens at the actual boundaries of the cortex.

Let $\rho(x, y, z)$ be the density of fluorophores staining the actin cortex. Consider an orthogonal section of the actin cortex and assuming than the axial density of fluorophores is approximatively constant in the axial direction at the scale of the axial resolution. Hence, the problem is simplified into a 1D problem where we can approximate the cortex with a rectangular function[1,2] with a thickness $h_0$:

$$\rho(x) = \begin{cases} 1, & \text{if } 0 \leq x \leq h_0 \\ 0, & \text{otherwise} \end{cases}$$

Values 0 and 1 were chosen by simplicity without any loss of generality. One can instead consider, respectively, values (background) and (background + signal) instead. The measured intensity $I(x)$ corresponds to the cortex fluorophore density $\rho(x)$ convolved by the PSF $G(x)$ :

$$I(x) = \rho(x) \circledast G(x)$$

$$I(x) = \int_{-\infty}^{+\infty} \rho(x) G(x - t) \mathrm{d}t = \int_{0}^{h_0} G(x - t) \mathrm{d}t$$

We approximate the PSF with a resolution $\sigma$ (under the form of the standard deviation) by a Gaussian function:

$$G(x) = \frac{1}{\sqrt{2\pi\sigma^2}} e^{-\frac{x^2}{2\sigma^2}}$$

However, the derivation is true for any symmetrical PSF. Using an integration by substitution with $\phi = \frac{t-x}{\sqrt{2\sigma^2}}$:

$$I(x) = \frac{1}{\sqrt{2\pi\sigma^2}} \int_{0}^{h_0} e^{-\frac{(t-x)^2}{2\sigma^2}} \mathrm{d}t = \frac{1}{\sqrt{\pi}} \int_{\frac{-x}{\sqrt{2\sigma^2}}}^{\frac{h_0-x}{\sqrt{2\sigma^2}}} e^{-\phi^2} \mathrm{d}\phi$$

$$I(x) = \frac{1}{\sqrt{\pi}} \left( \int_{\frac{-x}{\sqrt{2\sigma^2}}}^{0} e^{-\phi^2} \mathrm{d}\phi + \int_{0}^{\frac{h_0-x}{\sqrt{2\sigma^2}}} e^{-\phi^2} \mathrm{d}\phi \right) = \frac{1}{2} \left( \operatorname{erf}\left( \frac{x}{\sqrt{2\sigma^2}} \right) + \operatorname{erf}\left( \frac{h_0 - x}{\sqrt{2\sigma^2}} \right) \right)$$

With the error function defined as:

$$\operatorname{erf}(x) \equiv \frac{2}{\sqrt{\pi}} \int_{0}^{x} e^{-t^2} \, dt$$

Taking the limit:

$$\lim_{h_0 \to \infty} I(x) = \frac{1}{2} \left( \operatorname{erf}\left( \frac{x}{\sqrt{2\sigma^2}} \right) + 1 \right)$$

Hence, $x = 0$ is the trivial solution of $I(x) = \frac{1}{2}$. Therefore, the position of the cortex is correctly estimated by taking the abscise for half-maximum of the signal. The same logic can be applied on the other side of the cortex by symmetry. Because the two positions of half-maxima are asymptotically unbiased, the FWHM is an unbiased estimator of the cortex thickness: $\text{FWHM} \rightarrow h_0$. Because the two cortex boundaries are treated independently, the argument can be easily generalized to asymmetric profiles of fluorophores density:

$$\rho(x) = \begin{cases} \text{Background}_1 & \text{if} \quad x < 0 \\ \text{Background}_2 & \text{if} \quad x > h_0 \\ \text{Signal} & \text{otherwise} \end{cases}$$

The threshold where cortex thickness $h_0$ is thick enough to consider the bias negligeable depends on the PSF resolution $\sigma$. In the limit $h_0 \rightarrow 0$ (fluorophore profile is a Dirac function): $\text{FWHM} \rightarrow 2\sqrt{2 \ln 2}\,\sigma$, giving an upper bound for the bias. Intermediate bias values can be determined numerically (**Fig. 2B**). In the main text, the FWHM-based estimate of cortex thickness is noted $h_{0,\text{f}}$, in contrast to the thickness estimated with the pincher $h_{0,\text{p}}$ and the theoretical unloaded thickness $h_0$. For condition averages, fluorescence- and pincher-based thickness measurements were in good agreement although fluorescence-based measurements were slightly higher (**Fig. 3F**). Fluorescence-based measurements include the contributions of actin-based protrusions such as *filipodia* or retraction fibers[3] as well as actin interdigitations in at intercellular contacts[4,5], while the magnetic pincher probably crushes, buckles or bends these structures, which could explain the difference. Our fluorescence-based measurements are also slightly higher than previous ones at the equatorial plane of mitotic HeLa cells[6] or non-adherent Jurkat T-cell[7], both exhibiting few actin-based protrusions compared to our adherent cells (**Fig. 3C**). Moreover, this difference can be attributed to the fact that we directly measure the FWHM of the actin signal while Clark *et al.* relied on a corrected distance between the peaks of the membrane signal and the actin signal[6].

#### **Supporting text SM2**: Cortical F-actin architecture mildly relies on Arp2/3-mediated actin branching.

While actin branching by Arp2/3 plays no substantial role in the regulation of cortex thickness, stiffness, and their changes upon intercellular adhesion (**Fig. S2D-G**), we questioned its implication in the changes in F-actin alignment along cortex contour $\rho_{rel}$ and disorder $\psi$ induced by intercellular adhesion. To test this, we inhibited Arp2/3 with CK-666 (**Fig. S6A**). The treatment had no effect on $\rho_{rel}$ or $\psi$ in isolated cells, whether fixed or live (**Fig. S6B,C,F,G**). In the epithelium, Arp2/3 inhibition decreased $\rho_{rel}$ but not significantly in fixed cells (**Fig. S6B,C**), maybe because of the lower inhibitor concentration used, and significantly decreased $\psi$ but to levels still much closer to that in untreated epithelia than to that in isolated cells (**Fig. S6F,G**).

In doublets, where cortex mechanics were less different between free surfaces and the contact than they were between isolated cells and cells in the epithelium (**Fig. 1D,E,J,K**), Arp2/3 inhibition did abolish the difference in $\rho_{rel}$ between free surfaces and the cell-cell junctions, whether in live or fixed samples (**Fig. S6D,E**), and in $\psi$ too but only in live cells (**Fig. S6H,I**), once again, probably because of the lower concentration used.

Since F-actin disorder $\psi$ varied with cell circularity in isolated cells (**Fig. 5G-H**), we used a multiple linear regression model on live cell data to test whether F-actin architectural changes upon Arp2/3 inhibition associated with cell circularity (**Fig. S6J-K**). This analysis revealed that once the effect of cell circularity is controlled for, Arp2/3 inhibition actually increases F-actin alignment to cortex contour both in isolated cells and in epithelium conditions (**Table S5**). However, the effect of CK-666 on $\psi$ was not significant once other covariables are included in the analysis (**Table S6**) even though a trend between treated and non-treated was still visible (**Fig. S6K**).

Taken together, Arp2/3 inhibition slightly increased F-actin alignment to cortex contour in both isolated cells and epithelium conditions, and increased F-actin order to some extent in epithelium, as expected for less branched F-actin networks. However, the effects were small and inconsistently significant. Inhibition of Arp2/3 did not consistently revert cortical F-actin organization in epithelia to its level in isolated cells, it only did so to a larger extent in cell doublets. These small effects are coherent with the absence of measurable effects on cortex mechanics under Arp2/3 inhibition (**Fig. S2D-G**). Therefore, we conclude that Arp2/3 has only mild effects on the cortex architecture remodelling upon intercellular adhesion that are too small to substantially impact its mechanics, and that other, yet to be identified pathways must be involved too. It does not exclude this existence of branched actin layer[8] that has critical biological functions at intercellular contacts[9–12] but it reveals that this sub-population is quantitatively minor and does not dominate the mechanical response of the cortex.

### Figures

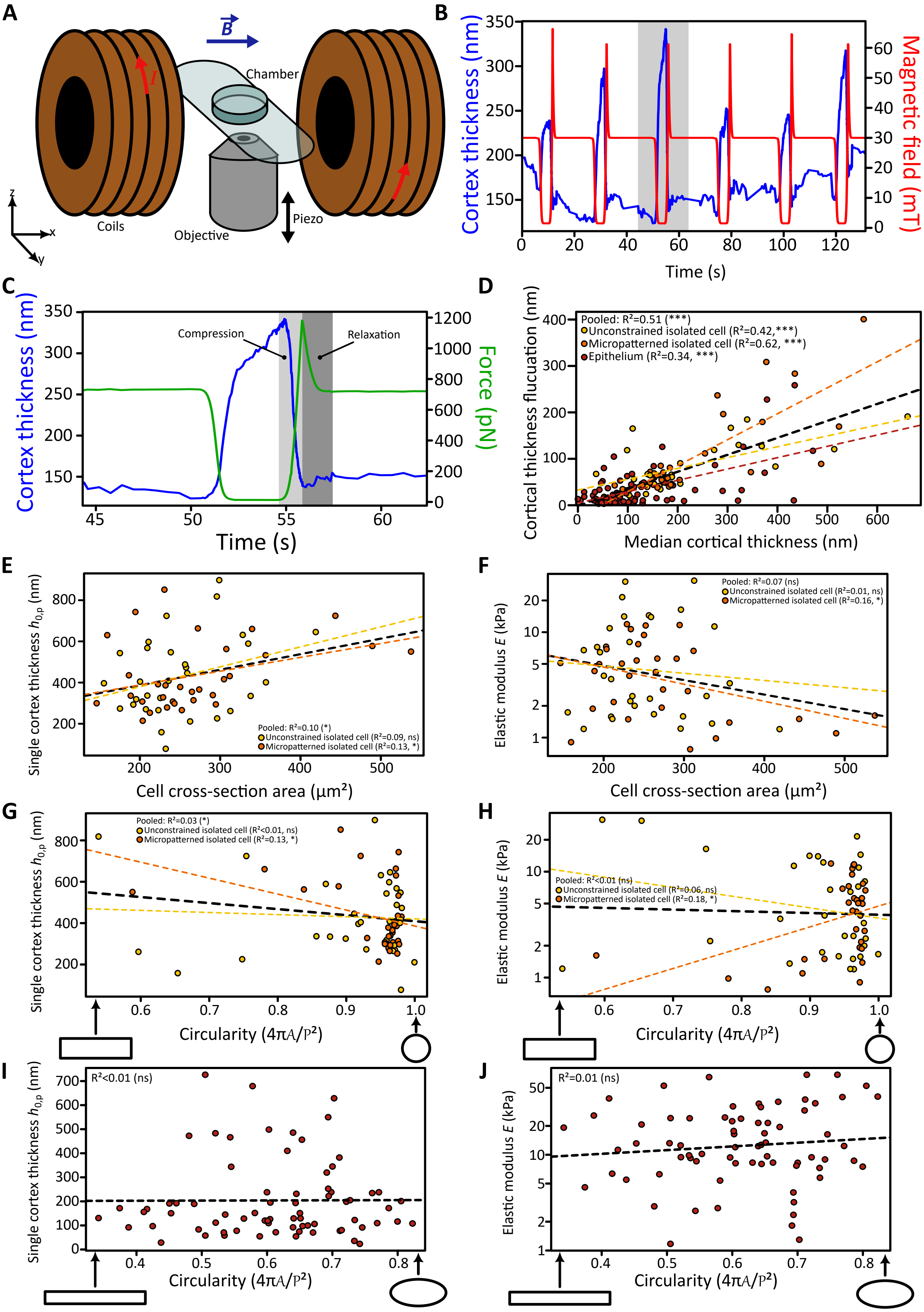

A
$\vec{B}$
I
Chamber
Coils
Objective
Piezo
z
x
y
B
Cortex thickness (nm)
350
300
250
200
150
Magnetic field (mT)
60
50
40
30
20
10
0
0 20 40 60 80 100 120
Time (s)
C
Cortex thickness (nm)
350
300
250
200
150
Compression
Relaxation
Force (pN)
1200
1000
800
600
400
200
0
45 50 55 60
Time (s)
D
Cortical thickness flucuation (nm)
400
300
200
100
0
Pooled: R²=0.51 (***)
Unconstrained isolated cell (R²=0.42,***)
Micropatterned isolated cell (R²=0.62, ***)
Epithelium (R²=0.34, ***)
0 100 200 300 400 500 600
Median cortical thickness (nm)
E
Single cortex thickness $h_{0,p}$ (nm)
800
600
400
200
Pooled: R²=0.10 (*)
Unconstrained isolated cell (R²=0.09, ns)
Micropatterned isolated cell (R²=0.13, *)
200 300 400 500
Cell cross-section area (µm²)
F
Elastic modulus E (kPa)
20
10
5
2
1
Pooled: R²=0.07 (ns)
Unconstrained isolated cell (R²=0.01, ns)
Micropatterned isolated cell (R²=0.16, *)
200 300 400 500
Cell cross-section area (µm²)
G
Single cortex thickness $h_{0,p}$ (nm)
800
600
400
200
Pooled: R²=0.03 (*)
Unconstrained isolated cell (R²<0.01, ns)
Micropatterned isolated cell (R²=0.13, *)
0.6 0.7 0.8 0.9 1.0
Circularity (4πA/P²)
H
Elastic modulus E (kPa)
20
10
5
2
1
Pooled: R²<0.01 (ns)
Unconstrained isolated cell (R²=0.06, ns)
Micropatterned isolated cell (R²=0.18, *)
0.6 0.7 0.8 0.9 1.0
Circularity (4πA/P²)
I
Single cortex thickness $h_{0,p}$ (nm)
700
600
500
400
300
200
100
0
R²<0.01 (ns)
0.4 0.5 0.6 0.7 0.8
Circularity (4πA/P²)
J
Elastic modulus E (kPa)
50
20
10
5
2
1
R²=0.01 (ns)
0.4 0.5 0.6 0.7 0.8
Circularity (4πA/P²)

**Figure S1. A.** Schematic representation of the magnetic pincher setup. A chamber containing adherent cells is observed with an inverted microscope. Two coils of conductive wires are positioned symmetrically with respect to the chamber. These pseudo-Helmoltz coils (i.e. the distance between the coils is the same order of magnitude as the radius of the coils) generates a quasi-uniform magnetic field if the same electrical current $I$ circulates through both coils in the same direction. **B**. Measured cortex thickness and magnetic field $B$ in a typical magnetic pincher experiment. Each magnetic pincher assay comprises 6 cycles of compression-decompression on the same cortex. One of the cycles is highlighted with the gray color and depicted in figure C. **C**. Cortex thickness and attraction force between the beads $F$ in a typical cycle. Each cycle comprises a near-zero force step, a compression step (light gray) and a relaxation phase (dark gray). Between these cycles, the force is maintained at an intermediate level to keep the beads close to each other with the cortex in between. **D**. Correlation between the cortical thickness fluctuations (difference between the 90% and 10% percentile of the cortex thickness measured between cycles) and the median cortical thickness (median of the cortex thickness measured between cycles). **E**. Correlation between single cortex thickness $h_{0,\mathrm{p}}$ and the cell cross-section area in both unconstrained and micropatterned isolated cell conditions. **F**. Correlation between elastic modulus $E$ and the cell circularity in both unconstrained and micropatterned isolated cell conditions. **G**. Correlation between single cortex thickness $h_{0,\mathrm{p}}$ and the cell cross-section area in both unconstrained isolated cell and micropatterned isolated cell conditions. **H**. Correlation between elastic modulus $E$ and the cell circularity in both unconstrained and micropatterned isolated cell conditions. **I**. Correlation between single cortex thickness $h_{0,\mathrm{p}}$ and the circularity in the epithelium condition. **J**. Correlation between elastic modulus $E$ and the circularity in the epithelium condition. In D-J, the sample sizes are: $n_{\text{unconstrained isolated cell}} = 30$, $n_{\text{micropatterned isolated cell}} = 31$ and $n_{\text{epithelium}} = 72$, from 3 independent replications. In D-J, the significance of the correlation was evaluated with a t-test on the Pearson correlation coefficient. Significance is indicated with the following convention: ns $p>0.05$, * $p<0.05$, ** $p<0.01$ and *** $p<0.001$.

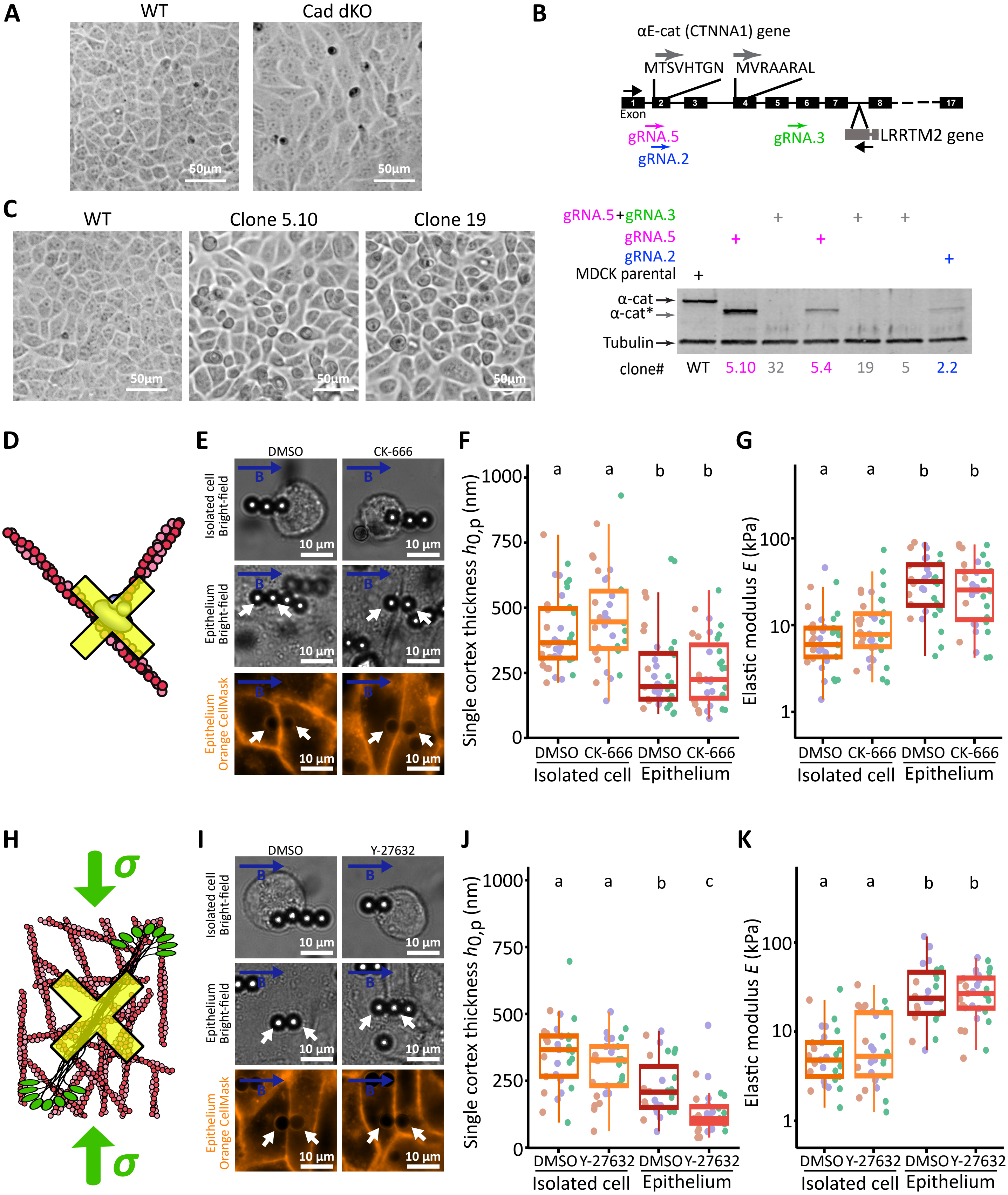

A
WT
Cad dKO
50µm
50µm
B
αE-cat (CTNNA1) gene
MTSVHTGN
MVRAARAL
1
2
3
4
5
6
7
8
17
Exon
gRNA.5
gRNA.2
gRNA.3
LRRTM2 gene
gRNA.5+gRNA.3
+ + +
gRNA.5
+ +
gRNA.2
+
MDCK parental
+
α-cat
α-cat*
Tubulin
clone#
WT
5.10
32
5.4
19
5
2.2
C
WT
Clone 5.10
Clone 19
50µm
50µm
50µm
D
E
DMSO
CK-666
Isolated cell Bright-field
Epithelium Bright-field
Epithelium Orange CellMask
B
B
10 µm
10 µm
B
B
10 µm
10 µm
B
B
10 µm
10 µm
F
Single cortex thickness $h_{0,p}$ (nm)
1000
750
500
250
0
a
a
b
b
DMSO
CK-666
DMSO
CK-666
Isolated cell
Epithelium
G
Elastic modulus $E$ (kPa)
100
10
1
a
a
b
b
DMSO
CK-666
DMSO
CK-666
Isolated cell
Epithelium
H
σ
σ
I
DMSO
Y-27632
Isolated cell Bright-field
Epithelium Bright-field
Epithelium Orange CellMask
B
B
10 µm
10 µm
B
B
10 µm
10 µm
B
B
10 µm
10 µm
J
Single cortex thickness $h_{0,p}$ (nm)
1000
750
500
250
0
a
a
b
c
DMSO
Y-27632
DMSO
Y-27632
Isolated cell
Epithelium
K
Elastic modulus $E$ (kPa)
100
10
1
a
a
b
b
DMSO
Y-27632
DMSO
Y-27632
Isolated cell
Epithelium

**Figure S2. A.** Phase contrast of MDCK epithelia in the WT, and in E-cadherin and cadherin-6 dKO cell lines. **B.** CRISPR-Cas9 αE-catenin (CTNNA1) KO strategies. Western blot validation of the αE-catenin mutant MDCK cell lines. Clones 5.10, 5.4 and 2.2 still express a truncated version of the protein (noted α-cat*) corresponding to the C-terminal including the F-Actin Binding Domain (FABD). **C**. Phase contrast of MDCK epithelia in the WT, αE-catenin truncated clone 5.10 and full KO clone 19. **D**. Principle of actin branching inhibition using the Arp2/3 inhibitor CK-666. **E**. Representative images of the magnetic pincher experiment with CK-666. Blue arrows show the orientation of the magnetic field. White arrows highlight the pair of beads compressing the cortex in the epithelium condition. **F**. Single cortex thickness. **G**. Elastic modulus. In F-G, the sample sizes are: $n_{\text{isolated cell,DMSO}} = 41$, $n_{\text{isolated cell,CK-666}} = 39$, $n_{\text{epithelium,DMSO}} = 36$ and $n_{\text{epithelium,CK-666}} = 35$, from 3 independent replications indicated by the color of the dots. In F-G, significance was evaluated with a Welch ANOVA and Games-Howell post-hoc test. **H**. Principle of myosin inhibition using the ROCK inhibitor Y-27632. **I**. Representative images of the magnetic pincher experiment with Y-27632. Blue arrows show the orientation of the magnetic field. White arrows highlight the pair of beads compressing the cortex in the epithelium condition. **J**. Single cortex thickness. **K**. Elastic modulus. In J-K, the sample sizes are: $n_{\text{isolated cell,DMSO}} = 29$, $n_{\text{isolated cell,Y-27632}} = 30$, $n_{\text{epithelium,DMSO}} = 27$ and $n_{\text{epithelium,Y-27632}} = 31$, from 3 independent replications indicated by the color of the dots. In J-K, significance was evaluated with a Kruskal-Wallis test and a Dunn post-hoc test with Holm-Bonferroni correction. In F-G and J-K, isolated cells are micropatterned on 20μm diameter fibronectin coated disks. On this figure, each point represents an individual pinching event on a cell/pair of cells (the 6 cycles of compression are averaged). The p-values are reported under the Compact Letter Display format: conditions sharing a common letter are not significantly different at the 5% level of significance.

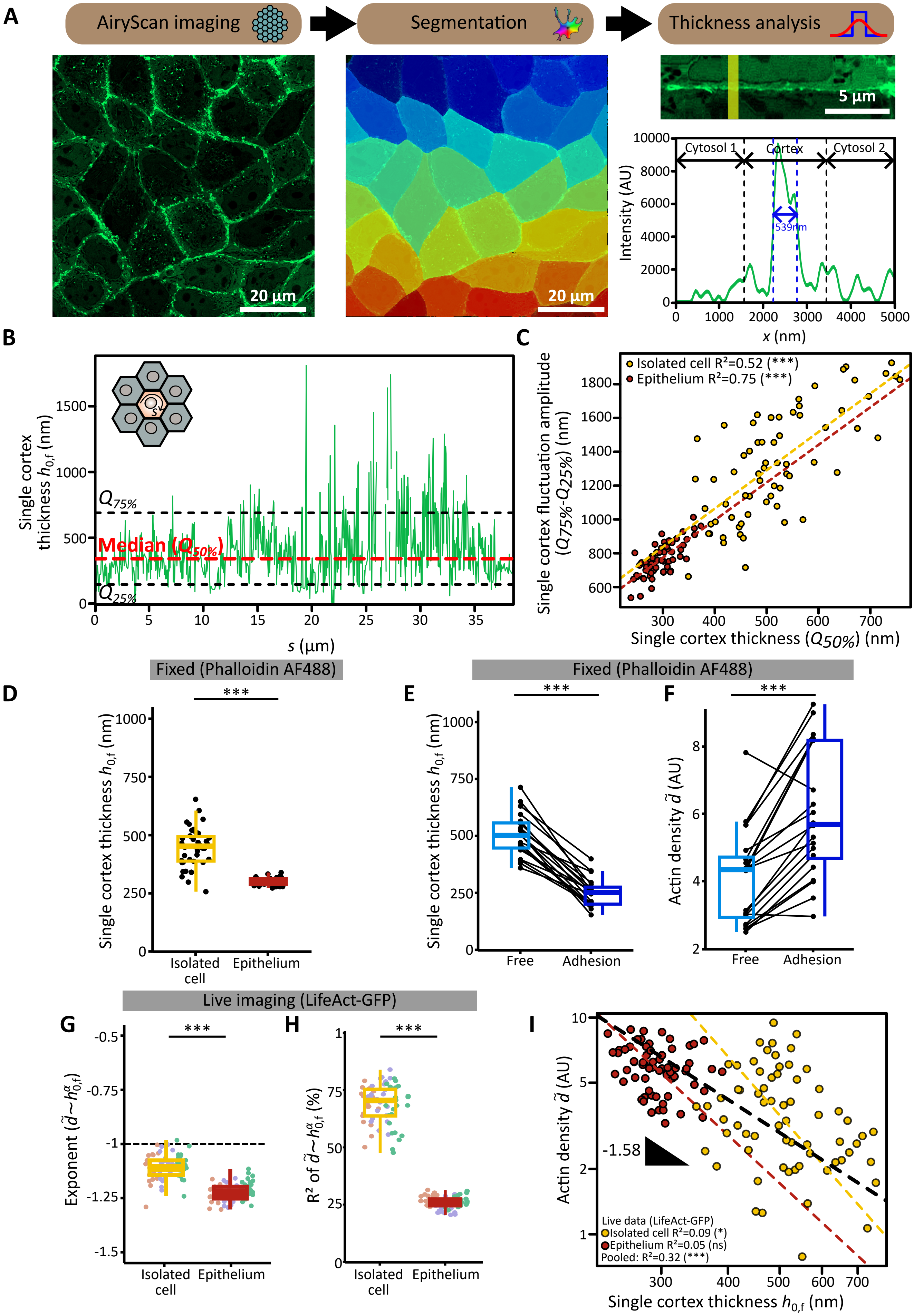


A
AiryScan imaging
Segmentation
Thickness analysis
20 µm
20 µm
5 µm
Intensity (AU)
0 2000 4000 6000 8000 10000
Cytosol 1
Cortex
Cytosol 2
539nm
0 1000 2000 3000 4000 5000
$x$ (nm)
B
Single cortex thickness $h_{0,f}$ (nm)
0 500 1000 1500
$Q_{75\%}$
Median ($Q_{50\%}$)
$Q_{25\%}$
S
0 5 10 15 20 25 30 35
$s$ (µm)
C
Single cortex fluctuation amplitude ($Q_{75\%}$-$Q_{25\%}$) (nm)
600 800 1000 1200 1400 1600 1800
Isolated cell $R^2$=0.52 (***)
Epithelium $R^2$=0.75 (***)
300 400 500 600 700
Single cortex thickness ($Q_{50\%}$) (nm)
Fixed (Phalloidin AF488)
D
***
Single cortex thickness $h_{0,f}$ (nm)
0 250 500 750 1000
Isolated cell
Epithelium
Fixed (Phalloidin AF488)
E
***
Single cortex thickness $h_{0,f}$ (nm)
0 250 500 750 1000
Free
Adhesion
F
***
Actin density $\tilde{d}$ (AU)
2 4 6 8
Free
Adhesion
Live imaging (LifeAct-GFP)
G
***
Exponent ($\tilde{d} \sim h_{0,f}^{\alpha}$)
-0.5 -0.75 -1 -1.25 -1.5
Isolated cell
Epithelium
H
***
$R^2$ of $\tilde{d} \sim h_{0,f}^{\alpha}$ (%)
0 25 50 75 1
Isolated cell
Epithelium
I
Actin density $\tilde{d}$ (AU)
1 2 5 10
-1.58
Live data (LifeAct-GFP)
Isolated cell $R^2$=0.09 (*)
Epithelium $R^2$=0.05 (ns)
Pooled: $R^2$=0.32 (***)
300 400 500 600 700
Single cortex thickness $h_{0,f}$ (nm)

**Figure S3. A.** Optical cortex thickness measurement pipeline. Cells with actin staining are measured using an AiryScan microscope. Individual cells are segmented manually or with CellPose (see methods). Actin profiles are straightened and orthogonal intensity profiles (yellow rectangle) are analyzed. Profiles are discretized into 3 regions: one cortex and two cytosols (or one cytosol and one extracellular region if outside of a cell-cell junction). Cortex thickness $h_{0,\mathrm{f}}$ is measured using FWHM. **B**. Typical local cortex thickness for a LifeAct-GFP cell in an epithelium along its perimeter $s$. Red line is the median value, and dashed lines represent 25% and 75% quantiles. **C**. Correlation between the median cortex thickness and cortex fluctuation amplitude (defined as the difference between the 75% and 25% quantile) for live cells. Dashed lines are the least squares regression lines. Samples sizes are: $n_{\text{isolated cell}} = 66$, and $n_{\text{epithelium}} = 65$, from 3 independent replications. The significance of the correlation was evaluated with a t-test on the Pearson correlation coefficient. **D**. Single cortex optical thickness measured in fixed cells. In D, the significance was evaluated with a Welch t-test. **E**. Single cortex optical measured in fixed doublets. The values in the free region are averages over the two cells. **F**. Cortex density measured in fixed cell doublets. The values in the free region are averages over the two cells. In E-F, sample size is: $n_{\text{doublet}} = 40$, in a single repetition. In E-F, the significance was evaluated with a paired t-test. **G**. Exponent $\alpha$ of the power law fit $\tilde{d} \sim h_{0,\mathrm{f}}^{\alpha}$ between local cortex thickness $h_{0,\mathrm{f}}$ and local actin density $\tilde{d}$ evaluated along cell's perimeter. Data from live cells. Dashed line indicates an exponent of -1 i.e. a model where actin quantity is constant. **H**. Coefficient of determination $R^2$ of the power law fit $\tilde{d} \sim h_{0,\mathrm{f}}^{\alpha}$ between local cortex thickness $h_{0,\mathrm{f}}$ and local actin density $\tilde{d}$ evaluated along cell's perimeter. Data from live cells. In G-H, the significance was evaluated with a Welch t-test. In G-H, Samples sizes are: $n_{\text{isolated cell}} = 66$, and $n_{\text{epithelium}} = 65$, from 3 independent replications indicated by the color of the dots. **I**. Correlation between actin density and the optical cortex thickness across the population in live cells. The slope for the isolated cells condition is $-2.80 \pm 1.14$ and for the epithelium $-2.29 \pm 1.20$. Dashed line is the standardized major axis regression line. Samples sizes are: $n_{\text{isolated cell}} = 66$, and $n_{\text{epithelium}} = 65$, from 3 independent replications. The significance of the correlation was evaluated with a t-test on the Pearson correlation coefficient. Significance is indicated with the following convention: ns $p>0.05$, * $p<0.05$, ** $p<0.01$ and *** $p<0.001$.

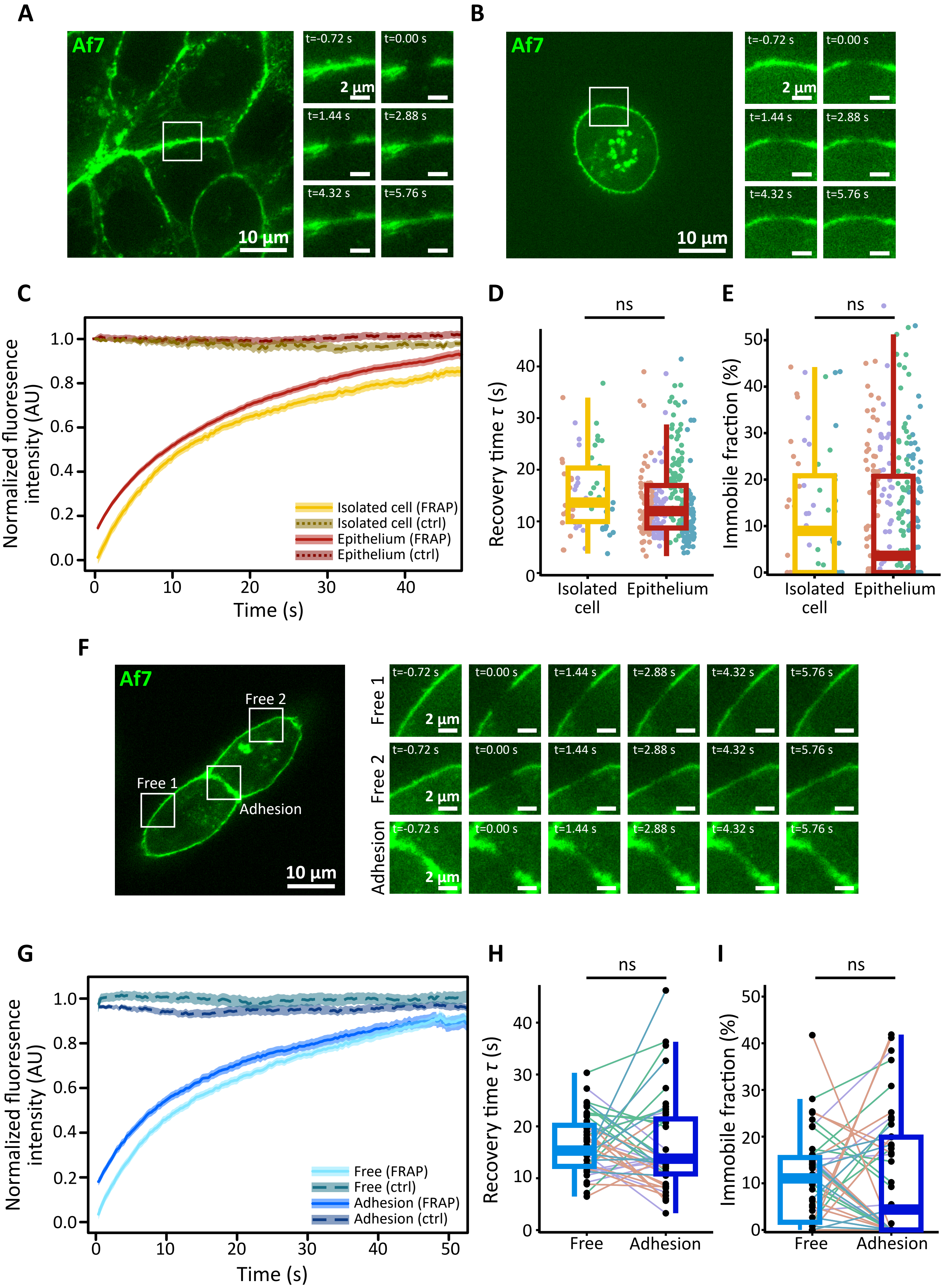


A
Af7
10 µm
t=-0.72 s
2 µm
t=0.00 s
t=1.44 s
t=2.88 s
t=4.32 s
t=5.76 s
B
Af7
10 µm
t=-0.72 s
2 µm
t=0.00 s
t=1.44 s
t=2.88 s
t=4.32 s
t=5.76 s
C
Normalized fluorescence intensity (AU)
1.0
0.8
0.6
0.4
0.2
0.0
0 10 20 30 40
Time (s)
Isolated cell (FRAP)
Isolated cell (ctrl)
Epithelium (FRAP)
Epithelium (ctrl)
D
ns
Recovery time τ (s)
40
30
20
10
0
Isolated cell
Epithelium
E
ns
Immobile fraction (%)
50
40
30
20
10
0
Isolated cell
Epithelium
F
Af7
Free 2
Free 1
Adhesion
10 µm
Free 1
t=-0.72 s
2 µm
t=0.00 s
t=1.44 s
t=2.88 s
t=4.32 s
t=5.76 s
Free 2
t=-0.72 s
2 µm
t=0.00 s
t=1.44 s
t=2.88 s
t=4.32 s
t=5.76 s
Adhesion
t=-0.72 s
2 µm
t=0.00 s
t=1.44 s
t=2.88 s
t=4.32 s
t=5.76 s
G
Normalized fluorescence intensity (AU)
1.0
0.8
0.6
0.4
0.2
0.0
0 10 20 30 40 50
Time (s)
Free (FRAP)
Free (ctrl)
Adhesion (FRAP)
Adhesion (ctrl)
H
ns
Recovery time τ (s)
40
30
20
10
0
Free
Adhesion
I
ns
Immobile fraction (%)
50
40
30
20
10
0
Free
Adhesion

**Fig. S4. A.** Representative image of a Af7 cell in an epithelium. Inset shows the bleached region. Cortex is photo-bleached at $t = 0$. **B**. Representative image of an isolated Af7 cell. Inset shows the bleached region. Cortex is photo-bleached at $t = 0$. **C**. Averaged FRAP recovery curves. Fluorescence intensity is normalized to 1 on the pre-bleach frame. Ctrl curves correspond to unbleached regions in the cortex. Lines are averages and shades correspond to the SEM. **D**. Typical recovery time $\tau$ per cell. **E**. Immobile fraction per cell. In C-E, sample sizes are: $n_{\text{isolated cell}} = 66$, and $n_{\text{epithelium}} = 298$, from 4 independent replications indicated by the color of the dots. In D-E, the significance was evaluated with a Welch t-test. **F**. Representative image of a Af7 doublet. Inset shows the bleached regions; each doublet is photo-bleached at $t = 0$. **G**. Averaged FRAP recovery curves. Fluorescence intensity is normalized to 1 on the pre-bleach frame. Ctrl curves correspond to unbleached regions in the cortex. Lines are averaged and shades correspond to the SEM. **H**. Typical recovery time $\tau$ per doublet. The values in the free region are averages over the two cells. **I**. Immobile fraction per doublet. The values in the free region are averages over the two cells. In G-I, sample size is: $n_{\text{doublet}} = 41$, from 4 independent replications indicated by the color of the dots. In H-I, the significance was evaluated with a Welch t-test. Significance is indicated with the following convention: ns $p > 0.05$, * $p < 0.05$, ** $p < 0.01$ and *** $p < 0.001$. On this figure, individual recovery curves were fitted with a one-phase association model (**see methods**).

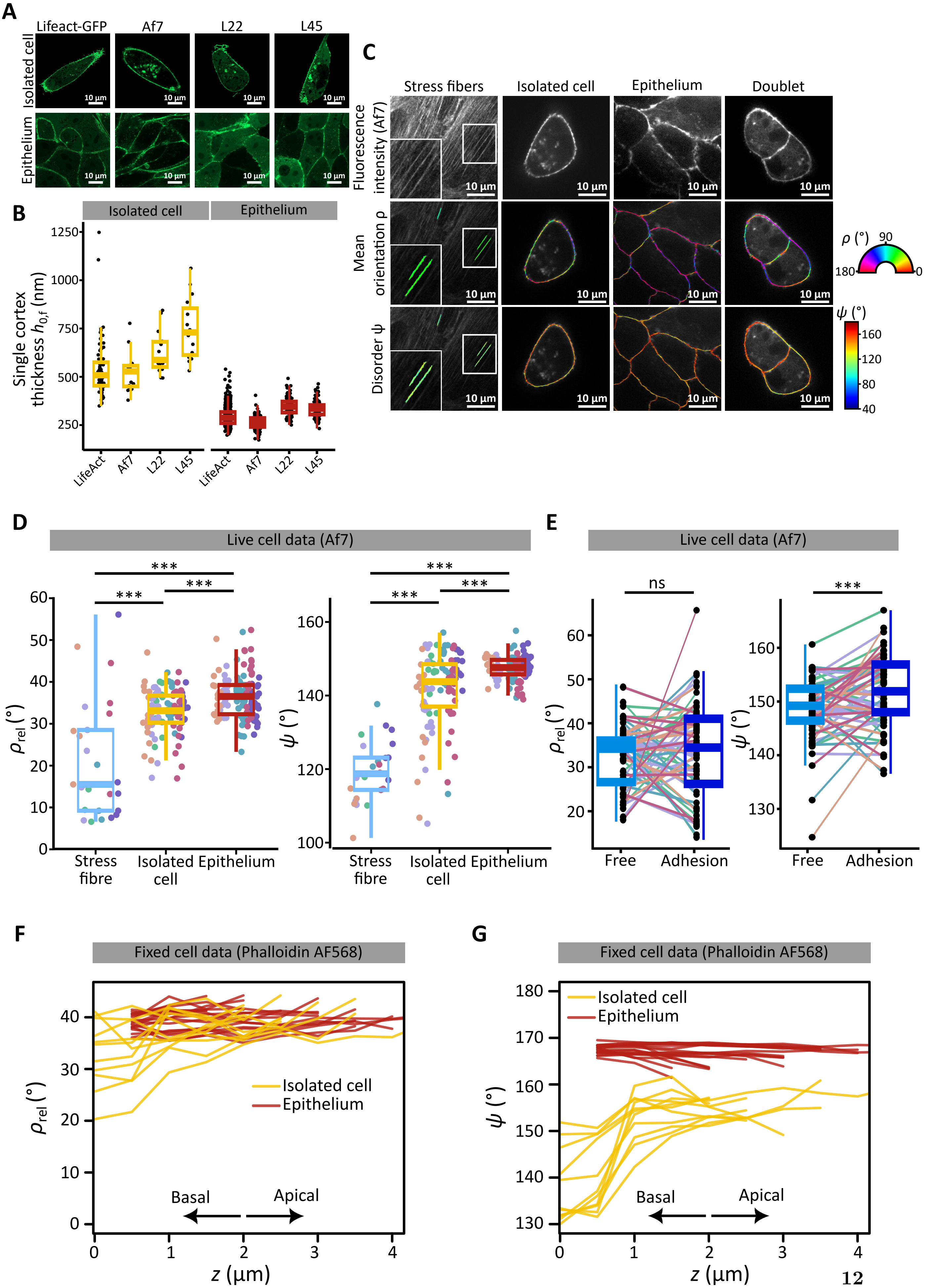

A
Lifeact-GFP
Af7
L22
L45
Isolated cell
Epithelium
10 µm
B
Isolated cell
Epithelium
Single cortex thickness $h_{0,f}$ (nm)
1250
1000
750
500
250
LifeAct
Af7
L22
L45
LifeAct
Af7
L22
L45
C
Stress fibers
Isolated cell
Epithelium
Doublet
Fluorescence intensity (Af7)
Mean orientation ρ
Disorder ψ
10 µm
$\rho$ (°)
90
180
0
$\psi$ (°)
160
120
80
40
D
Live cell data (Af7)
***
***
***
$\rho_{rel}$ (°)
60
50
40
30
20
10
0
Stress fibre
Isolated cell
Epithelium
***
***
***
$\psi$ (°)
160
140
120
100
Stress fibre
Isolated cell
Epithelium
E
Live cell data (Af7)
ns
$\rho_{rel}$ (°)
60
50
40
30
20
Free
Adhesion
***
$\psi$ (°)
160
150
140
130
Free
Adhesion
F
Fixed cell data (Phalloidin AF568)
$\rho_{rel}$ (°)
40
30
20
10
0
Isolated cell
Epithelium
Basal
Apical
0
1
2
3
4
$z$ (µm)
G
Fixed cell data (Phalloidin AF568)
$\psi$ (°)
180
170
160
150
140
130
Isolated cell
Epithelium
Basal
Apical
0
1
2
3
4
$z$ (µm)

**Fig. S5. A.** Representative AiryScan images of stable MDCK lines expressing either Lifeact-GFP, Af7, L22 or L45. **B**. Optical cortex thickness measurements. Sample sizes are: $n_{\text{isolated cell,Lifeact}} = 68$, $n_{\text{isolated cell,Af7}} = 15$, $n_{\text{isolated cell,L22}} = 15$, $n_{\text{isolated cell,L45}} = 15$, $n_{\text{epithelium,Lifeact}} = 604$, $n_{\text{epithelium,Af7}} = 136$, $n_{\text{epithelium,L22}} = 86$ and $n_{\text{epithelium,L45}} = 103$, from 1 independent replication, except for Lifeact data that are from the same 3 independent replications as in figure 3. Each point represents the median thickness per cell. **C**. Representative polarimetry measurements of live cells expressing the actin probe Af7. The first row depicts the total intensity (sum over 18 polarization angles). The second row depicts sticks whose colors and orientations indicate the mean orientation $\rho$, superimposed on intensity images. The third row depicts sticks whose colors indicate the disorder $\psi$ and whose orientations indicate the mean orientation $\rho$, superimposed on intensity images. Inserts emphasize details of stress fibers. **D**. Stress fiber and cortical actin (for isolated cell or in epithelium) mean orientation relative to the ROI axis (stress fiber axis or tangent to the cortex contour (see **methods**) for isolated and epithelium conditions), and stress fiber and cortical actin disorder (for isolated cell and epithelium conditions) of Af7 live samples. Sample sizes are: $n_{\text{stress fiber}} = 25$, $n_{\text{isolated cell}} = 107$ and $n_{\text{epithelium}} = 113$, from 6 independent replications indicated by the color of the dots. The significance was evaluated with a Kruskal-Wallis test and a Dunn *post-hoc* test with Holm-Bonferroni correction. **E**. Cortical actin mean orientation relative to the tangent of the cortex contour (see **methods**), and cortical actin disorder in doublets of Af7 live samples. The values in the free region are averages over the two cells. Sample size is: $n_{\text{doublet}} = 58$, from 6 independent replications indicated by the color of the dots. The significance was evaluated with a paired t-test. In D-E, each point is a cell (for isolated cell), a pair of cells (doublet) or an average of all cells in the field of view (epithelium). **F**. Cortical actin mean orientation relative to the tangent of cortex contour (see **methods**) as a function of the z position. Data from Phalloidin AlexaFluor 568 stained fixed samples. At $z=0$ in the epithelium, only stress fibers are visible, and no measurement of the lateral cortex is possible. **G**. Cortical actin disorder as a function of the z position. At $z=0$ in the epithelium, only stress fibers are visible, and no measurement of the lateral cortex is possible. In F-G, each line represents averages per cell for each z position. Significance is indicated with the following convention: ns $p>0.05$, * $p<0.05$, ** $p<0.01$ and *** $p<0.001$.

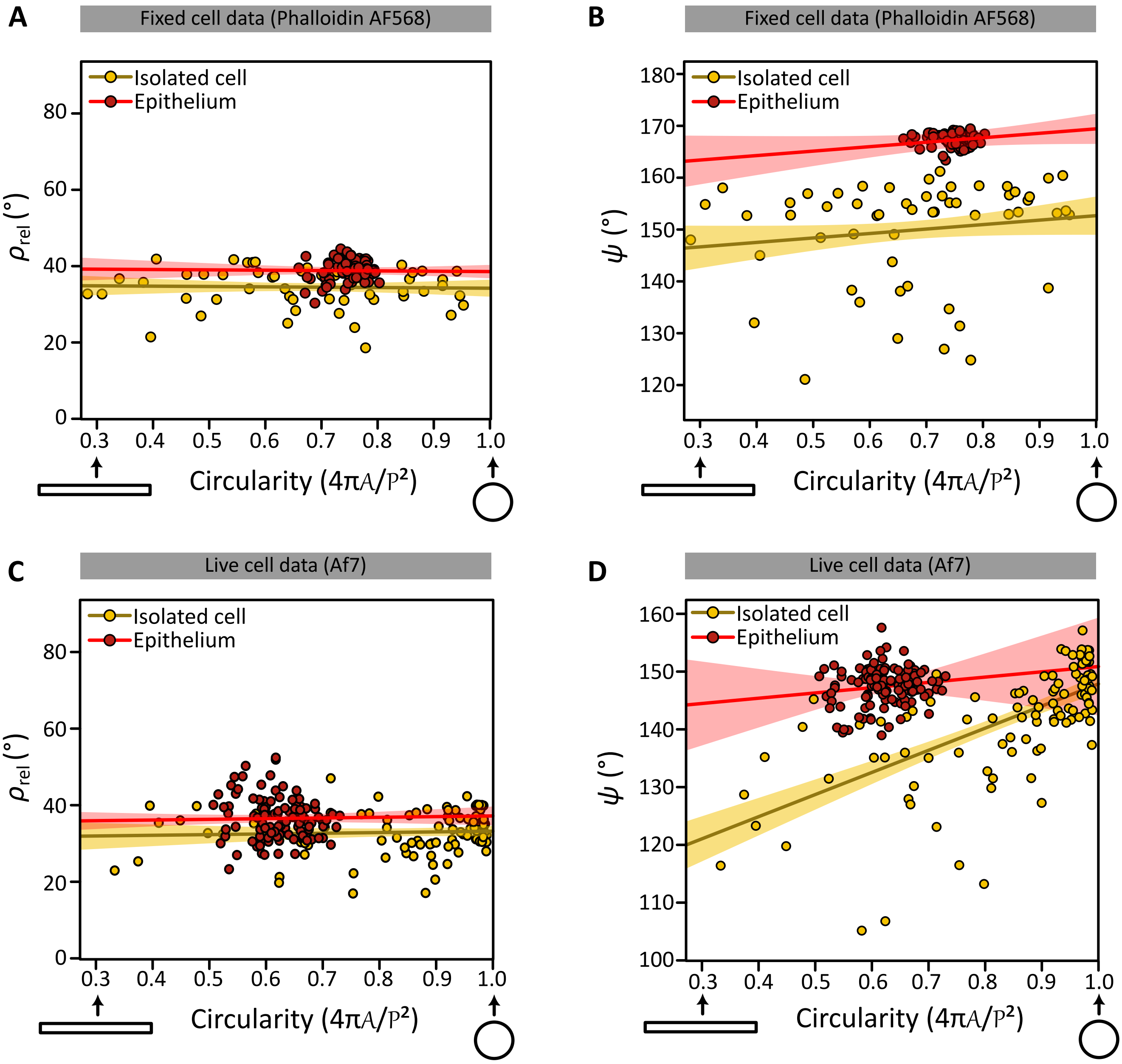



**Fig. S6. A.** Mean orientation relative to reference (tangent to the cortex contour (see **methods**)) as a function of the cell circularity. Data from Phalloidin AlexaFluor 568 stained fixed samples. Solid lines are the multiple linear regression model's lines and shades are the 95% confidence interval. **B**. Disorder as a function of the cell circularity. Data from Phalloidin AlexaFluor 568 stained fixed samples. Solid lines are the multiple linear regression model's lines and shades are the 95% confidence interval. In A-B, sample sizes are: $n_{\text{isolated cell}} = 56$ and $n_{\text{epithelium}} = 76$, from 3 independent replications. **C.** Mean orientation relative to reference (tangent to the cortex contour (see **methods**)) as a function of the cell circularity. Data from Af7 live samples. Solid lines are the multiple linear regression model's lines and shades are the 95% confidence interval. **D**. Disorder as a function of the cell circularity. Data from Af7 live samples. Solid lines are the multiple linear regression model's lines and shades are the 95% confidence interval. In C-D, sample sizes are: $n_{\text{isolated cell}} = 107$ and $n_{\text{epithelium}} = 113$, from 6 independent replications. Each point is a cell (for isolated cell), or an average of all cells in the field of view (epithelium).

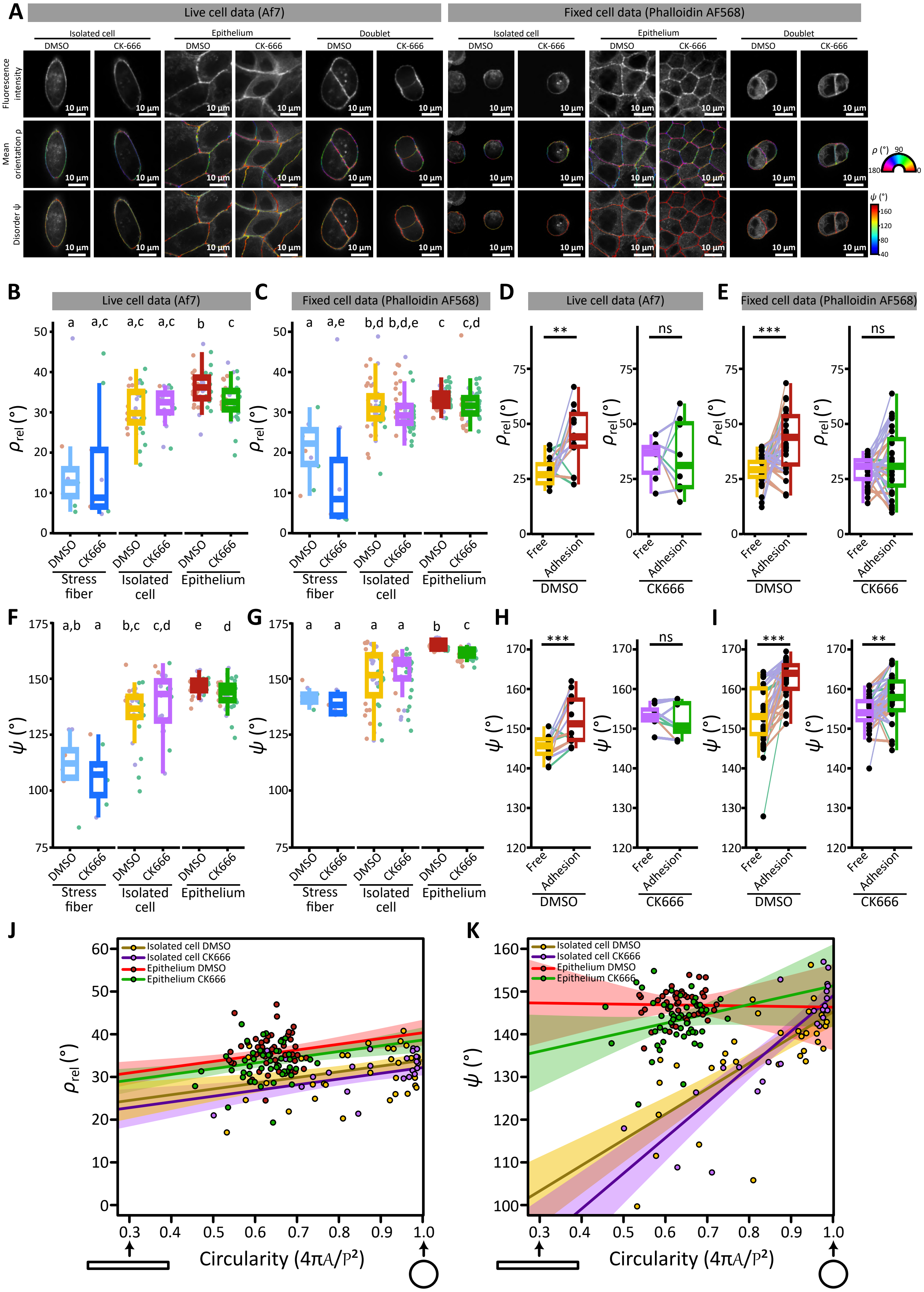

A
Live cell data (Af7)
Fixed cell data (Phalloidin AF568)
Isolated cell
Epithelium
Doublet
Isolated cell
Epithelium
Doublet
DMSO
CK-666
DMSO
CK-666
DMSO
CK-666
DMSO
CK-666
DMSO
CK-666
DMSO
CK-666
Fluorescence intensity
Mean orientation ρ
Disorder ψ
10 µm
ρ (°)
180 90 0
ψ (°)
160
120
80
40
B
Live cell data (Af7)
a a,c a,c a,c b c
$ρ_{rel}$ (°)
50 40 30 20 10 0
DMSO CK666 DMSO CK666 DMSO CK666
Stress fiber
Isolated cell
Epithelium
C
Fixed cell data (Phalloidin AF568)
a a,e b,d b,d,e c c,d
$ρ_{rel}$ (°)
50 40 30 20 10 0
DMSO CK666 DMSO CK666 DMSO CK666
Stress fiber
Isolated cell
Epithelium
D
Live cell data (Af7)
**
ns
$ρ_{rel}$ (°)
75 50 25 0
Free Adhesion
DMSO
$ρ_{rel}$ (°)
75 50 25 0
Free Adhesion
CK666
E
Fixed cell data (Phalloidin AF568)
***
ns
$ρ_{rel}$ (°)
75 50 25 0
Free Adhesion
DMSO
$ρ_{rel}$ (°)
75 50 25 0
Free Adhesion
CK666
F
a,b a b,c c,d e d
ψ (°)
175 150 125 100 75
DMSO CK666 DMSO CK666 DMSO CK666
Stress fiber
Isolated cell
Epithelium
G
a a a a b c
ψ (°)
175 150 125 100 75
DMSO CK666 DMSO CK666 DMSO CK666
Stress fiber
Isolated cell
Epithelium
H
***
ns
ψ (°)
170 160 150 140 130 120
Free Adhesion
DMSO
ψ (°)
170 160 150 140 130 120
Free Adhesion
CK666
I
***
**
ψ (°)
170 160 150 140 130 120
Free Adhesion
DMSO
ψ (°)
170 160 150 140 130 120
Free Adhesion
CK666
J
Isolated cell DMSO
Isolated cell CK666
Epithelium DMSO
Epithelium CK666
$ρ_{rel}$ (°)
60 50 40 30 20 10 0
0.3 0.4 0.5 0.6 0.7 0.8 0.9 1.0
Circularity ($4πA/P^2$)
K
Isolated cell DMSO
Isolated cell CK666
Epithelium DMSO
Epithelium CK666
ψ (°)
160 150 140 130 120 110 100
0.3 0.4 0.5 0.6 0.7 0.8 0.9 1.0
Circularity ($4πA/P^2$)

**Fig. S7. A.** Representative polarimetry measurements of live expressing Af7 or fixed cells stained with phalloidin AlexaFluor 568. The first row depicts the total intensity (sum over 18 polarization angles). The second row depicts sticks whose colors and orientations indicate the mean orientation $\rho$, superimposed on intensity images. The third row depicts sticks whose colors indicate disorder $\psi$ and whose orientations indicate the mean orientation $\rho$, superimposed on intensity images. **B**. Stress fiber and cortical actin (for isolated cells and in the epithelium) mean orientation relative to the ROI axis (stress fiber axis or tangent to the cortex contour (see **methods**) for isolated and epithelium conditions). Data from lived samples expressing Af7. **C**. Stress fiber and cortical actin (for isolated cells and in epithelium) mean orientation relative to the ROI axis (stress fiber axis or tangent to the cortex contour (see **methods**) for isolated and epithelium conditions). Data from Phalloidin AlexaFluor568 stained fixed samples. **D**. Cortical actin mean orientation relative to the tangent of the cortex contour (see **methods**) in doublets. Data from lived samples expressing Af7. **E**. Cortical actin mean orientation relative to the tangent of the cortex contour (see **methods**) in doublets. Data from Phalloidin AlexaFluor568 stained fixed samples. **F**. Stress fiber and cortical actin (for isolated cells and in epithelium) disorder. Data from live samples expressing Af7. In B and F, samples sizes are: $n_{\text{stress fiber,DMSO}} = 9$, $n_{\text{stress fiber,CK-666}} = 9$, $n_{\text{isolated cell,DMSO}} = 33$, $n_{\text{isolated cell,CK-666}} = 24$, $n_{\text{epithelium,DMSO}} = 46$ and $n_{\text{epithelium,CK-666}} = 49$, from 3 independent replications indicated by the color of the dots. **G**. Stress fibre and cortical actin (for isolated cells and in epithelium) disorder. Data from Phalloidin AlexaFluor568 stained fixed samples. In C and G, sample sizes are: $n_{\text{stress fiber,DMSO}} = 10$, $n_{\text{stress fiber,CK-666}} = 9$, $n_{\text{isolated cell,DMSO}} = 49$, $n_{\text{isolated cell,CK-666}} = 56$, $n_{\text{epithelium,DMSO}} = 58$ and $n_{\text{epithelium,CK-666}} = 55$, from 3 independent replications indicated by the color of the dots. In B-C and F-G, the significance was evaluated with a Kruskal-Wallis test and a Dunn *post-hoc* test with Holm-Bonferroni correction. **H**. Cortical actin disorder in live doublets expressing Af7. In D and H, sample sizes are: $n_{\text{doublet,DMSO}} = 14$ and $n_{\text{doublet,CK-666}} = 8$, from 3 independent replications indicated by the color of the dots. In D and H, the significance was evaluated with a paired Wilcoxon test. **I**. Cortical actin disorder in doublets. Data from Phalloidin AlexaFluor568 stained fixed samples. In E and I, sample sizes are: $n_{\text{doublet,DMSO}} = 33$ and $n_{\text{doublet,CK-666}} = 33$, from 3 independent replications indicated by the color of the dots. In E and I, the significance was evaluated with a paired t-test. **J**. Cortical actin mean orientation relative to reference (tangent to the cortex contour (**see methods**)) as a function of the cell circularity. Data from lived samples expressing Af7. Solid lines are the multiple linear regression model, and shades are the 95% confidence interval. **K**. Cortical actin disorder as a function of the cell circularity. Data from lived samples expressing Af7. Solid lines are the multiple linear regression model, and shades are the 95% confidence interval. In J-K, sample sizes are: $n_{\text{isolated cell,DMSO}} = 33$, $n_{\text{isolated cell,CK-666}} = 24$, $n_{\text{epithelium,DMSO}} = 46$ and $n_{\text{epithelium,CK-666}} = 49$, from 3 independent replications. In this figure, each point is a cell (for isolated cells), a pair of cells (for doublets) or an average of all cells in the filed of view (for epithelia). The p-values are reported under the Compact Letter Display format: conditions sharing a common letter are not significantly different at the 5% level of significance. Otherwise, significance is indicated with the following convention: ns $p>0.05$, * $p<0.05$, ** $p<0.01$ and *** $p<0.001$.

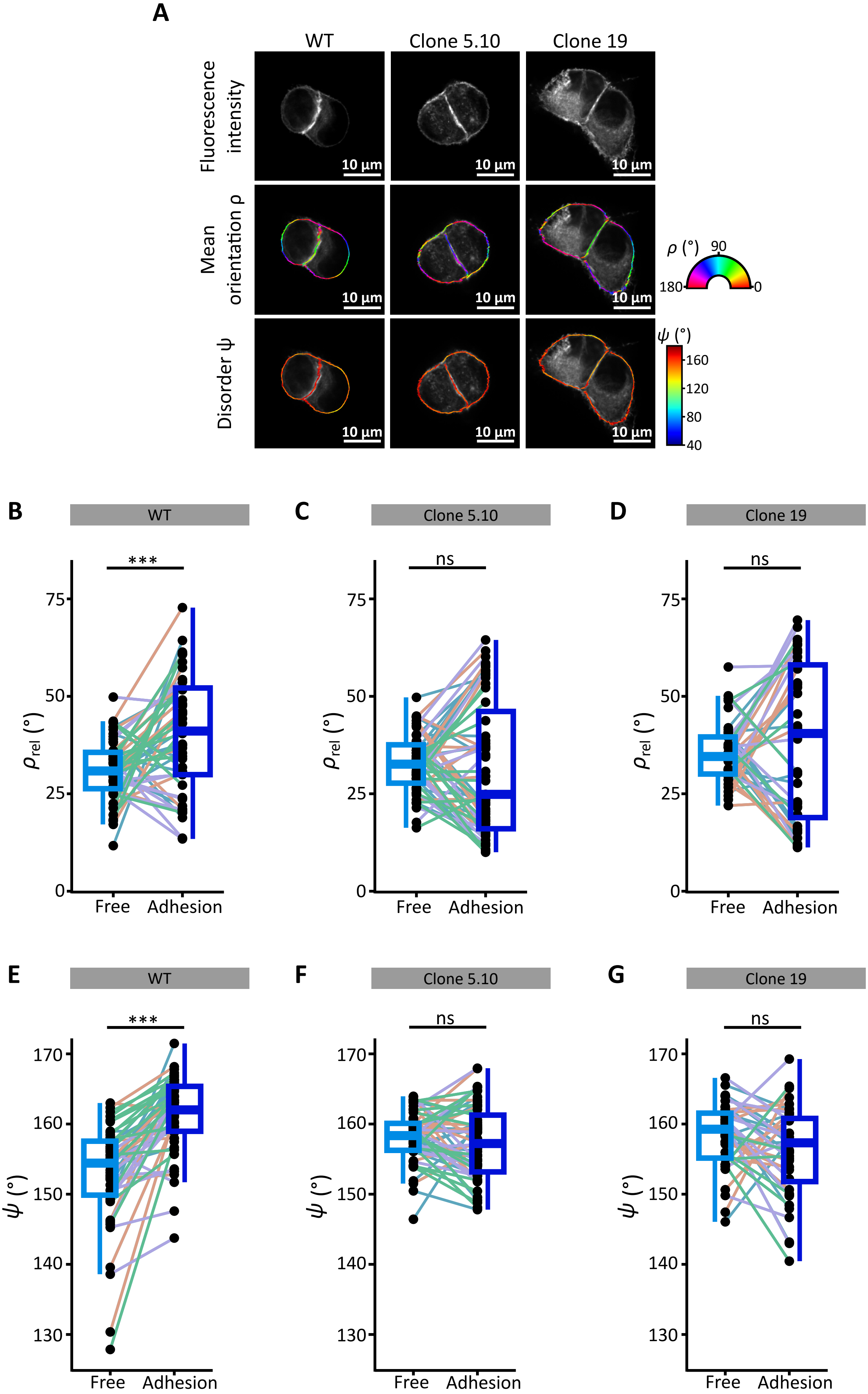

A
WT
Clone 5.10
Clone 19
Fluorescence intensity
10 µm
10 µm
10 µm
Mean orientation ρ
10 µm
10 µm
10 µm
ρ (°)
180
90
0
Disorder ψ
10 µm
10 µm
10 µm
ψ (°)
160
120
80
40
B
WT
***
$ρ_{rel}$ (°)
75
50
25
0
Free
Adhesion
C
Clone 5.10
ns
$ρ_{rel}$ (°)
75
50
25
0
Free
Adhesion
D
Clone 19
ns
$ρ_{rel}$ (°)
75
50
25
0
Free
Adhesion
E
WT
***
ψ (°)
170
160
150
140
130
Free
Adhesion
F
Clone 5.10
ns
ψ (°)
170
160
150
140
130
Free
Adhesion
G
Clone 19
ns
ψ (°)
170
160
150
140
130
Free
Adhesion

**Fig. S8. A.** Representative polarimetry measurements of fixed cells stained with phalloidin AlexaFluor 568. The first row depicts the total intensity (sum over 18 polarization angles). The second row depicts sticks whose colors and orientations indicate the mean orientation $\rho$, superimposed on intensity images. The third row depicts sticks whose colors indicate disorder $\psi$ and whose orientations indicate the mean orientation $\rho$, superimposed on intensity images. **B**. Cortical actin mean orientation relative to the tangent of the cortex contour (see **methods**) in WT doublets. **C**. Cortical actin mean orientation relative to the tangent of the cortex contour (see **methods**) in clone 5.10 doublets. **D**. Cortical actin mean orientation relative to the tangent of the cirtex contour (see **methods**) in clone 19 doublets. **E**. Cortical actin disorder in WT doublets. **F**. Cortical actin disorder in clone 5.10 doublets. **G**. Cortical actin disorder in clone 19 doublets. On this figure, data come from phalloidin AlexaFluor 568 stained fixed samples. Sample sizes on this figure are: $n_{\text{doublet,WT}} = 49$, $n_{\text{doublet,5.10}} = 55$ and $n_{\text{doublet,19}} = 40$, from 4 independent replications indicated by the color of the dots. In A-F, significance was evaluated with a paired t-test. In this figure, each pair of points is a doublet. The values in the free region are averages over the two cells. Significance is indicated with the following convention: ns $p>0.05$, * $p<0.05$, ** $p<0.01$ and *** $p<0.001$.

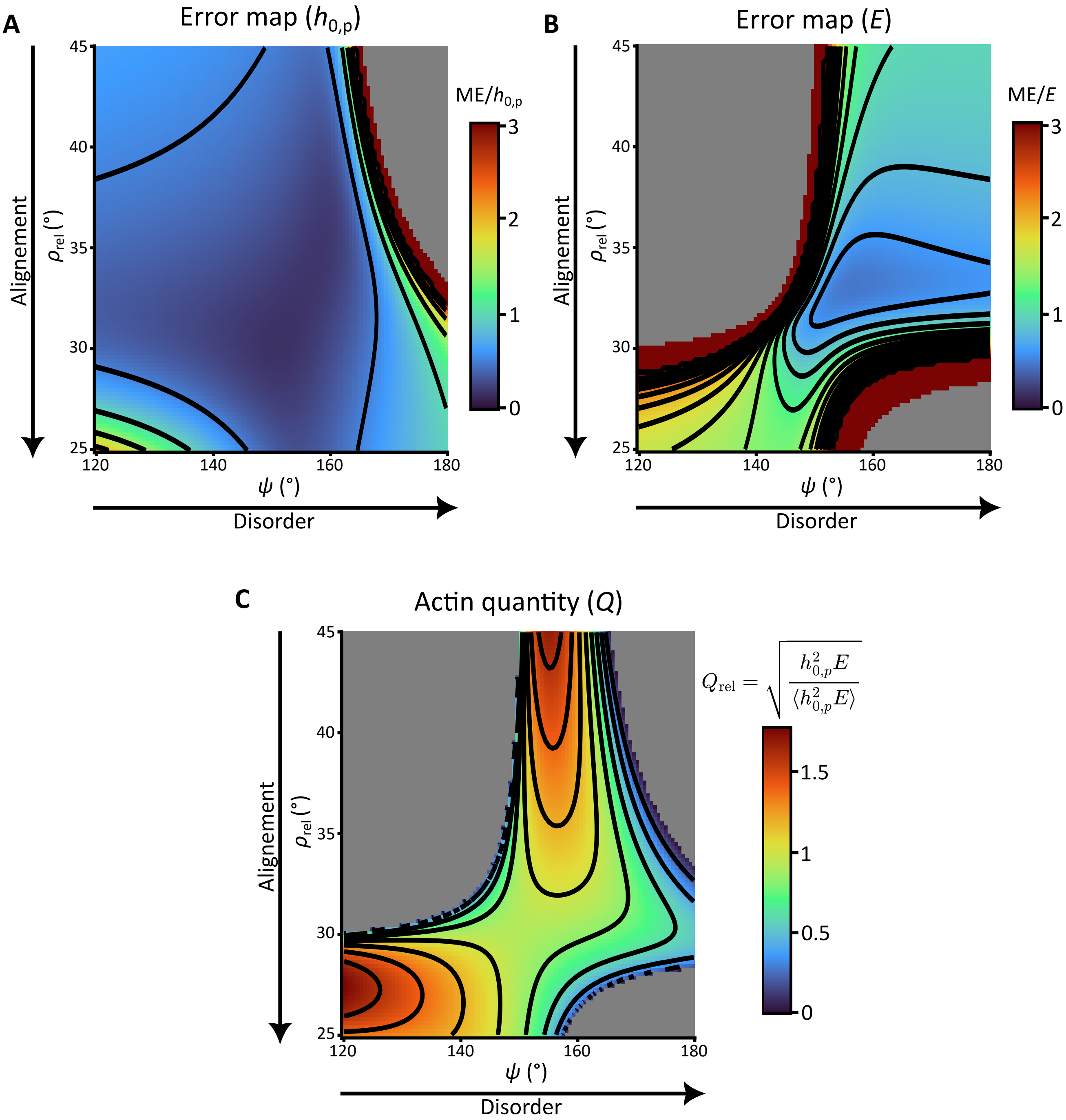



**Fig. S9. A.** Relative error on the cortex thickness $h_{0,\text{p}}$. Relative error is expressed as the error margin (half of the width of the 95% confidence interval) divided by the predicted $h_{0,\text{p}}$. **B.** Relative error on the cortex elastic modulus $E$. Relative error is expressed as the error margin (half of the width of the 95% confidence interval) divided by the predicted $E$. **C.** Prediction of the relative actin quantity $Q_{\text{rel}}$ in a $(\psi, \rho_{\text{rel}})$ space. Actin quantity $Q$ was computed as $\sqrt{h_{0,\text{p}}^2 E}$ using predictions from models in Fig. 7C-D for the values of $h_{0,\text{p}}$ and $E$. The actin quantity was normalized by the averaged actin quantity over the observed range $\left\langle \sqrt{h_{0,\text{p}}^2 E} \right\rangle$. In A-C, gray values indicate unphysical predictions (negative values) and dark lines are the isolines.

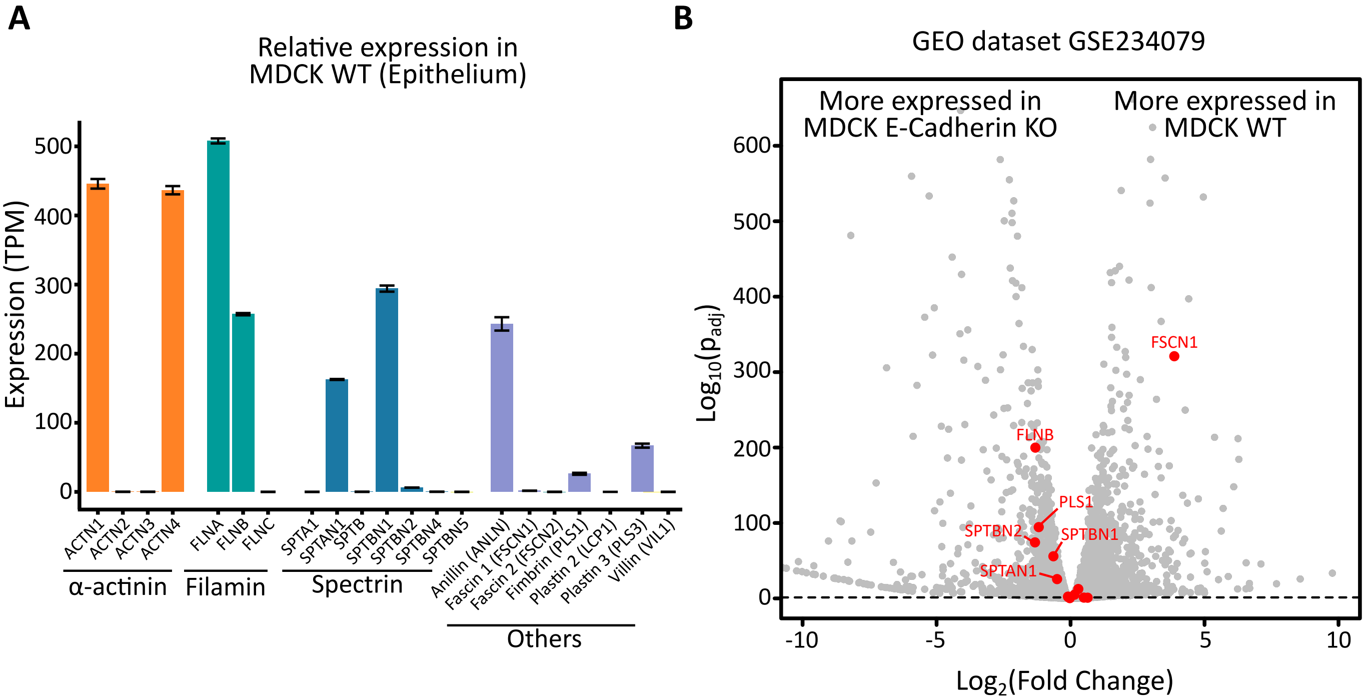


**Fig. S10. A.** Relative expression of actin crosslinkers in MDCK WT epithelia. Relative expression is measured as Transcripts Per Million (TPM). RNAseq data from the GEO public database (GSE234079). Errors bars are the SEM. **B.** Volcano plot. RNAseq from the GEO public database (GSE234079) comparing epithelia of MDCK WT and MDCK KO for the E-cadherin (*CDH1*). In A-B, expression was measured in epithelium condition (70-80% confluent monolayer). Actin crosslinker transcripts are highlighted in red. The dataset contains 3 replicates.

### Tables

#### **Table S1.** Multiple linear regression model of Fig. S6A.

Multiple linear regression of cortical actin mean orientation $\rho_{\text{rel}}$ relative to a reference (tangent of the cortex contour (see **methods**)) in fixed cells (stained with phalloidin AF568). The condition (isolated cell vs epithelium) is a dummy variable (takes value 0 in isolated cells and 1 in epithelium condition). To improve the interpretability of the regression coefficients, cell circularity was mean-centered prior to fitting the model. In this parameterization, the Epithelium coefficient $\beta_1$ represents the estimated difference between isolated cells and epithelium at the average level of Circularity. The addition of an interaction term does not significantly improve the model (F-test p-value>0.05). To be robust against heteroskedasticity, parameters’ estimates significance was made using sandwich estimator.

| Name | Estimate | Standard-error | p-value |
| --- | --- | --- | --- |
| Intercept $\beta_0$ | 34.4577 | 0.5470 | <2.2e-16 (***) |
| Epithelium $\beta_1$ | 4.3604 | 0.7362 | 2.7e-08 (***) |
| Mean-centered circularity $\beta_2$ | -0.8957 | 3.0236 | 0.7680 (ns) |

#### **Table S2.** Multiple linear regression model of Fig. S6B.

Multiple linear regression of cortical actin disorder $\psi$ in fixed cells (stained with phalloidin AF568). The condition (isolated cell vs epithelium) is a dummy variable (takes value 0 in isolated cells and 1 in epithelium condition). To improve the interpretability of the regression coefficients, circularity was mean-centered prior to fitting the model. In this parameterization, the Epithelium coefficient $\beta_1$ represents the estimated difference between isolated cells and epithelium at the average level of Circularity. The addition of an interaction term does not significantly improve the model (F-test p-value>0.05). To be robust against heteroskedasticity, parameters’ estimates significance was determined using sandwich estimator.

| Name | Estimate | Standard-error | p-value |
| --- | --- | --- | --- |
| Intercept $\beta_0$ | 150.2322 | 0.9074 | <2.2e-16 (***) |
| Epithelium $\beta_1$ | 16.7496 | 1.2213 | 5.948e-14 (***) |
| Mean-centered circularity $\beta_2$ | 8.5978 | 5.0157 | 0.0889 (ns) |

#### **Table S3.** Multiple linear regression model of Fig. S6C.

Multiple linear regression of cortical actin mean orientation $\rho_{\text{rel}}$ relative to a reference (tangent of the cortex contour (see **methods**)) in live cells (Af7 probe). The condition (isolated cell vs epithelium) is a dummy variable (takes value 0 in isolated cells and 1 in epithelium condition). To improve the interpretability of the regression coefficients, cell circularity was mean-centered prior to fitting the model. In this parameterization, the Epithelium coefficient $\beta_1$ represents the estimated difference between isolated cells and epithelium at the average level of Circularity. The addition of an interaction term does not significantly improve the model (F-test p-value>0.05). To be robust against heteroskedasticity, parameters’ estimates significance was determined using sandwich estimator.

| Name | Estimate | Standard-error | p-value |
| --- | --- | --- | --- |
| Intercept $\beta_0$ | 32.72270 | 0.74311 | <2.2e-16 (***) |
| Epithelium $\beta_1$ | 3.98688 | 1.11031 | 0.0004081 (***) |
| Mean-centered circularity $\beta_2$ | 1.77986 | 3.34680 | 0.5954045 (ns) |

**Table S4.** Multiple linear regression model of Fig. S6D.

Multiple linear regression of cortical actin disorder $\psi$ in live cells (Af7 probe). The condition (isolated cell vs epithelium) is a dummy variable (takes value 0 in isolated cells and 1 in epithelium condition). To improve the interpretability of the regression coefficients, circularity was mean-centered prior to fitting the model. In this parameterization, the Epithelium coefficient $\beta_1$ represents the estimated difference between isolated cells and epithelium at the average level of Circularity, while the interaction term tests whether the relationship between circularity and $\psi$ differs between conditions. The interaction term significantly improved the model (F-test p-value <0.05). To be robust against heteroskedasticity, parameters’ estimates significance was determined using sandwich estimator.

| Name | Estimate | Standard-error | p-value |
| --- | --- | --- | --- |
| Intercept $\beta_0$ | 137.4380 | 1.2345 | <2.2e-16 (***) |
| Epithelium $\beta_1$ | 10.9472 | 1.3620 | 5.948e-14 (***) |
| Mean-centered circularity $\beta_2$ | 38.3140 | 5.4665 | 3.023e-11 (***) |
| Interaction (Epithelium)*( Mean-centered circularity) $\beta_3$ | -29.1718 | 7.9598 | 0.0003114 (***) |

**Table S5.** Multiple linear regression model of Fig. S7J.

Multiple linear regression of cortical actin mean orientation $\rho_{\text{rel}}$ relative to a reference (tangent to the cortex contour (see **methods**)) in live cells (Af7 probe). The condition (isolated cell vs epithelium) is a dummy variable (takes value 0 in isolated cells and 1 in epithelium condition) as well as the drug (takes value 0 for DMSO and 1 for CK-666). To improve the interpretability of the regression coefficients, circularity was mean-centered prior to fitting the model. In this parameterization, the Epithelium coefficient $\beta_1$ represents the estimated difference between isolated cells and epithelium and CK-666 coefficient $\beta_2$ represents the estimated difference between DMSO and CK-666 condition, at the average level of Circularity. The addition of an interaction term does not significantly improve the model (F-test p-value>0.05). To be robust against heteroskedasticity, parameters’ estimates significance was determined using sandwich estimator.

| Name | Estimate | Standard-error | p-value |
| --- | --- | --- | --- |
| Intercept $\beta_0$ | 30.03316 | 1.13004 | <2.2e-16 (***) |
| Epithelium $\beta_1$ | 6.44757 | 1.45484 | 1.808e-5 (***) |
| CK-666 $\beta_2$ | -1.69823 | 0.73712 | 0.02262 (*) |
| Mean-centered circularity $\beta_3$ | 13.42170 | 4.78107 | 0.00567 (**) |

**Table S6.** Multiple linear regression model of Fig. S7K.

Multiple linear regression of cortical actin disorder $\psi$ in live cells (Af7 probe). The condition (isolated cell vs epithelium) is a dummy variable (takes value 0 in isolated cells and 1 in epithelium condition) as well as the drug (takes value 0 for DMSO and 1 for CK-666). To improve the interpretability of the regression coefficients, circularity was mean-centered prior to fitting the model. In this parameterization, the Epithelium coefficient $\beta_1$ represents the estimated difference between isolated cells and epithelium and CK-666 coefficient $\beta_2$ represents the estimated difference between DMSO and CK-666 condition, at the average level of Circularity, while the interaction term tests whether the relationship between circularity and $\psi$ differs between conditions. The included interaction term significantly improved the model without interaction (F-test p-value <0.05) but adding higher order interactions do not improve the model (F-test p-value > 0.05). To be robust against heteroskedasticity, parameters’ estimates significance was determined using sandwich estimator.

| Name | Estimate | Standard-error | p-value |
| --- | --- | --- | --- |
| Intercept $\beta_0$ | 128.0067 | 2.6220 | < 2.2e-16 (***) |
| Epithelium $\beta_1$ | 18.7290 | 3.1622 | 2.198e-8 (***) |
| CK-666 $\beta_2$ | -2.9035 | 4.2239 | 0.4929229 (ns) |
| Mean-centered circularity $\beta_3$ | 59.8818 | 12.0777 | 1.964e-6 (***) |
| Interaction (Epithelium)*(CK-666) $\beta_4$ | 1.2030 | 5.5138 | 0.8275916 (ns) |
| Interaction (Epithelium)*(Mean-centered circularity) $\beta_5$ | -61.2636 | 15.8588 | 0.0001683 (***) |
| Interaction (CK-666)*(Mean-centered circularity) $\beta_6$ | 23.2778 | 17.5391 | 0.1865313 (ns) |

**Table S7.** WLS models of Fig. 7.

Coefficients of the Weighted Linear Squares models. Because of our sample size is low, we do not measure the significance of each parameter bur rather relied on the global phenomenological agreement of the model with data (see methods for details).

| **Fit on $h_{0,p}$** | | | **Fit on $E$** | | |
| --- | --- | --- | --- | --- | --- |
| **Name** | **Estimate** | **Standard-error** | **Name** | **Estimate** | **Standard-error** |
| $a_0$ (Intercept) | -8428.00 | 4335.69 | $b_0$ (Intercept) | 2148.29 | 1216.66 |
| $a_1$ ($\rho_{rel}$) | 331.91 | 137.73 | $b_1$ ($\rho_{rel}$) | -72.98 | 38.01 |
| $a_2$ ($\psi$) | 55.95 | 27.52 | $b_2$ ($\psi$) | -14.08 | 8.05 |
| $a_3$ Interaction ($\rho_{rel}*\psi$) | -2.12 | 0.87 | $b_3$ Interaction ($\rho_{rel}*\psi$) | 0.48 | 0.25 |

### Captions of the supplementary movies

**Movie S1.** FRAP on an isolated GFP-UtrCH transfected cell. The white circle indicates the bleached area. Time is under min:sec format.

**Movie S2.** FRAP on GFP-UtrCH transfected cell in an epithelium. The white circle indicates the bleached area. Time is under min:sec format.

**Movie S3.** FRAP on GFP-UtrCH transfected cell doublet. The white circles indicate the bleached areas. Adhesion and both free surfaces are bleached. Time is under min:sec format.

**Movie S4.** FRAP on an isolated Af7 cell. The white circle indicates the bleached area. Time is under min:sec format.

**Movie S5.** FRAP on Af7 cell in an epithelium. The white circle indicates the bleached area. Time is under min:sec format.

**Movie S6.** FRAP on Af7 cell doublet. The white circles indicate the bleached areas. Adhesion and both free surfaces are bleached. Time is under min:sec format.
